# A single clonal lineage dominates populations of *Phytophthora infestans* across southern South America: an integrated characterization for durable, effector-informed resistance deployment in Argentina

**DOI:** 10.64898/2026.12.18.775373

**Authors:** Marcelo E. Juarez, A. M. Florencia Lucca, Juan M. Azcue, Joaquín Gómez, Valentina León, Marina Fumagalli, David E. L. Cooke, Kurt Lamour, Liliana M. Cano, Fernando F. Bravo-Almonacid, María E. Segretin

**Affiliations:** Instituto de Investigaciones en Ingeniería Genética y Biología Molecular “Dr. Héctor N. Torres” (INGEBI-CONICET), Ciudad Autónoma Buenos Aires, C1428ADN, Argentina; Departamento de Ciencias Básicas, Universidad Nacional de Luján (UNLu), Buenos Aires, B6700, Argentina; Laboratorio de Micología y Bacteriología, Área de Agronomía, Estación Experimental Agropecuaria Balcarce, Instituto Nacional de Tecnología Agropecuaria (INTA), Balcarce, Buenos Aires, B7620, Argentina; Departamento de Fisiología, Biología Molecular y Celular, Facultad de Ciencias Exactas y Naturales, Universidad de Buenos Aires, Ciudad Autónoma Buenos Aires, C1428EGA, Argentina; The James Hutton Institute, Invergowrie, Dundee, DD2 5DA, UK; Department of Biology, Tennessee Tech University, Cookeville, TN 38501, U.S.A; Department of Plant Pathology, University of Florida, Institute of Food and Agricultural Sciences, Indian River Research and Education Center, Fort Pierce, FL 34945, U.S.A; Departamento de Ciencia y Tecnología, Universidad Nacional de Quilmes, Bernal, Buenos Aires, B1876BXD, Argentina

## Abstract

Late blight, caused by the oomycete *Phytophthora infestans*, is the most destructive disease affecting potato yields worldwide, and its control is persistently challenged by the pathogen’s ability to overcome host resistance. Despite this impact, the populations of *P. infestans* present in Argentina had been characterized almost exclusively by microsatellite surveys, with no genome, transcriptome or effector data available for any Argentine isolate, limiting the design of effective, locally informed resistance strategies. To build knowledge of this population within a continental context, we assembled a dataset of 2,182 isolates from eleven Latin American countries and European and US reference panels, all genotyped with the same standardized 12-marker SSR panel and including 476 newly genotyped here. A single clonal lineage, EU_2_A1, dominates across southern South America, consistent with a broad displacement of the genotypic diversity that previously prevailed. Within this lineage, Argentine and Uruguayan isolates form a differentiated, regionally circumscribed sample of this single continental clone. Whole-genome sequencing of a representative Argentine isolate revealed a triploid genome, and RNA sequencing during infection characterized the effector repertoire it expresses. We then combined this effector profiling with infection assays of a panel of Argentine isolates on Spunta and Innovator, two of the most important potato cultivars in Argentina. All isolates were virulent on Spunta, whereas Innovator was resistant to some of them and susceptible to others, defining two virulence groups within a single clonal lineage. Finally, we used this information to select candidate *R* genes (*Rpi-blb2, Rpi-amr1* and *Rpi-amr3*), which conferred resistance to isolates of both groups in transgenic *Nicotiana benthamiana* lines. Together, these results provide a rational, effector-informed framework for the durable deployment of late blight resistance in the region.

## Introduction

*Phytophthora infestans*, the causal agent of potato late blight, remains one of the most destructive plant pathogens worldwide and continues to threaten potato production across all major potato-growing regions^1,2,3^. Disease management depends on intensive fungicide applications combined with the deployment of cultivars carrying major resistance (*R*) genes^4,5^. However, the durability of host resistance is frequently compromised by the rapid evolution and global spread of aggressive clonal lineages^6,7^. As a result, late blight remains a disease with high economic impact and strong environmental costs associated with intensive chemical control.

Although *P. infestans* was historically regarded as diploid^8,9^, several successful clonal lineages exhibit genomic expansions, including triploid or tetraploid architectures, which may enhance adaptability under field conditions^10^. These lineages can spread across continents, displace resident populations, and establish epidemiologically stable yet genetically flexible pathogen backgrounds^6,11^. Although dominance of clonal lineages might suggest limited genetic diversity, clonal populations of *P. infestans* can accumulate genomic structural alterations, gene copy number variation, and effector diversification that facilitate rapid adaptation without sexual recombination^10^. *P. infestans* secretes numerous effectors that manipulate host processes and promote virulence^8,12,13,14,15^. In response, nucleotide-binding leucine-rich repeat (NLR) immune receptors constitute a central layer of plant innate immunity by detecting intracellular effectors (particularly those of the RxLR class^8^) and activating defense responses^5,16^. Multiple NLRs, commonly referred to as resistance (*R*) genes, have been deployed in potato breeding^5,17,18^. However, resistance is frequently overcome through effector polymorphisms, deletions, or transcriptional silencing^19^. For example, loss of *AVR1* in field populations rapidly overcame *R1* resistance shortly after its deployment^5,20,21^; the emergence of the *AVR3a^EM^* allele rendered *R3a* ineffective^22^; and frameshift mutations in *AVR4* prevented recognition by *R4*^23^. Variation within the *AVRblb2* family can compromise *Rpi-blb2*–mediated resistance^24^ and silencing of *AVRvnt1* abolishes recognition by *Rpi-vnt1.1*^25^. These examples illustrate how shifts in effector repertoires directly translate into resistance failure in the field.

In Argentina, potato production is largely oriented toward the fresh market, with cv. Spunta accounting for more than 60% of the cultivated area^26^. Production is concentrated in southeastern Buenos Aires province, a region characterized by high humidity and favorable conditions for late blight development. Potato is the most important horticultural crop in the country, with recent national production of roughly 2.3 Mt from approximately 66,000 ha and yields near 35 t ha^−1^, among the highest in Latin America^27^. Late blight is the main biotic constraint on the crop. Across twenty consecutive growing seasons of field trials in this region, foliar blight developed every year, and fungicide protection raised marketable tuber yield by an average of 41.8%^28^. Under these conditions, disease management relies heavily on preventive fungicide applications throughout the growing season^1,29^. Spunta carries the *R1* resistance gene^18^; nevertheless, late blight outbreaks remain frequent, suggesting that this gene no longer provides effective protection. In the industrial processing sector, cv. Innovator is increasingly relevant in Argentina and carries *R1*, *R3a*, *R3b*, and *R2-like* genes^18^; however, whether these confer effective protection under field conditions depends on the effector complement of regional pathogen populations. Characterizing effector repertoires from local *P. infestans* populations is therefore essential to predict which *R* genes could improve resistance in these commercially relevant cultivars. Without such surveillance, breeding programs risk deploying genes that are already ineffective or prone to rapid breakdown.

The pathogen population behind these epidemics has changed substantially over the past three decades. Surveys spanning 1992 to 2010 recorded both mating types in Argentina, with A2 predominating in the 1990s (∼75% of isolates in 1992–1995), so sexual reproduction and oospore formation were possible; both Ia and IIa mitochondrial haplotypes were also present. By 2009–2010, the population had shifted to predominantly A1 and haplotype Ia and had become highly homogeneous at most SSR loci, with PiG11 the only marker still distinguishing isolates from different production regions^30,31^. Earlier characterization had assigned Argentine isolates to five A2 clonal lineages, AR_1 to AR_5, alongside BR_1^32^, and these have since been displaced by EU_2_A1^33^, the same lineage that replaced the BR_1 population of Uruguay^34^. Comparable displacements elsewhere have been attributed in part to the greater aggressiveness of EU_2_A1 relative to the lineages it replaced^35^. This turnover is well documented, but its consequences for the effector repertoire of the resident population, and for which resistance genes remain effective, have not been examined.

Recent studies based on simple sequence repeats (SSRs) have shown that populations of *P. infestans* are markedly structured across South America. While genetically diverse populations have been reported in countries such as Peru and Ecuador^36^, isolates belonging to the EU_2_A1 clonal lineage have been identified in southern South America, including Argentina, Bolivia, Uruguay, Chile, and Brazil^29,37^. These findings suggest that different epidemiological scenarios may exist across the continent, with clonal lineages potentially dominating most potato producing regions. In Argentina, however, the population structure of *P. infestans* requires further investigation^31,32^, and the effector repertoire of these South American lineages remains largely unexplored.

Here, we provide an integrated characterization of Argentine *P. infestans* populations, combining population genomics, transcriptomics, and functional analyses, and place it in the broader context of South American populations. By integrating 144 isolates characterized in this study with 47 publicly available Argentine isolates^29^, we assembled a dataset of 191 Argentine isolates spanning the major production regions, with historical isolates from 1999 and 2009. We confirm that the national population is genetically uniform and dominated by the EU_2_A1 clonal lineage, consistent with the clonal structure reported elsewhere in southern South America. Furthermore, we characterize the effector repertoire of a representative isolate (PiNSL-19) of the EU_2_A1 lineage to assess its compatibility with resistance genes deployed in potato cultivars widely grown in Argentina. Finally, we show that *R* genes selected based on the local effector repertoire can confer effective resistance in infection assays. Our findings provide a foundation for locally informed, continentally contextualized strategies for durable late blight management in Argentina.

## Results

### Continental population structure and dominance of a single clonal lineage in southern South America

To place the Argentine population within the broader Latin American population of *Phytophthora infestans*, we assembled a dataset of 2,182 *P. infestans* isolates genotyped with the same 12-marker SSR panel (Supplementary Table S1). Of these, 476 isolates from seven countries were contributed by this work: Brazil (n = 165), Argentina (n = 144), Chile (n = 109), Panama (n = 39), Uruguay (n = 16), Guatemala (n = 2) and Colombia (n = 1), sampled between 2006 and 2026 (Supplementary Fig. S1). We also included six historical isolates collected before 2000: four from Brazil (1998) and one undated isolate from Bolivia, assigned to the BR_1 lineage^32^, and one from Argentina (1999), assigned to AR_1^32^. These six isolates are part of the remaining 1,706 isolates, retrieved from previously published datasets and from the EuroBlight reference panel^29,36,37^. In total, the dataset comprises 2,091 isolates from 11 Latin American countries, plus 68 and 23 isolates from Europe and USA, respectively, used as controls (Fig. 1A). Twenty-four isolates from Peru originally designated PE_7.1 fell within EU_2_A1 in every analysis: twenty share a twelve-locus genotype with European EU_2_A1 reference isolates exactly, the remaining four isolates differ at one or two loci. All twenty-four were therefore treated as EU_2_A1 throughout, giving 641 EU_2_A1 isolates. Both the original and the analysis label are given for every isolate in Supplementary Table S1.

**Figure 1.**
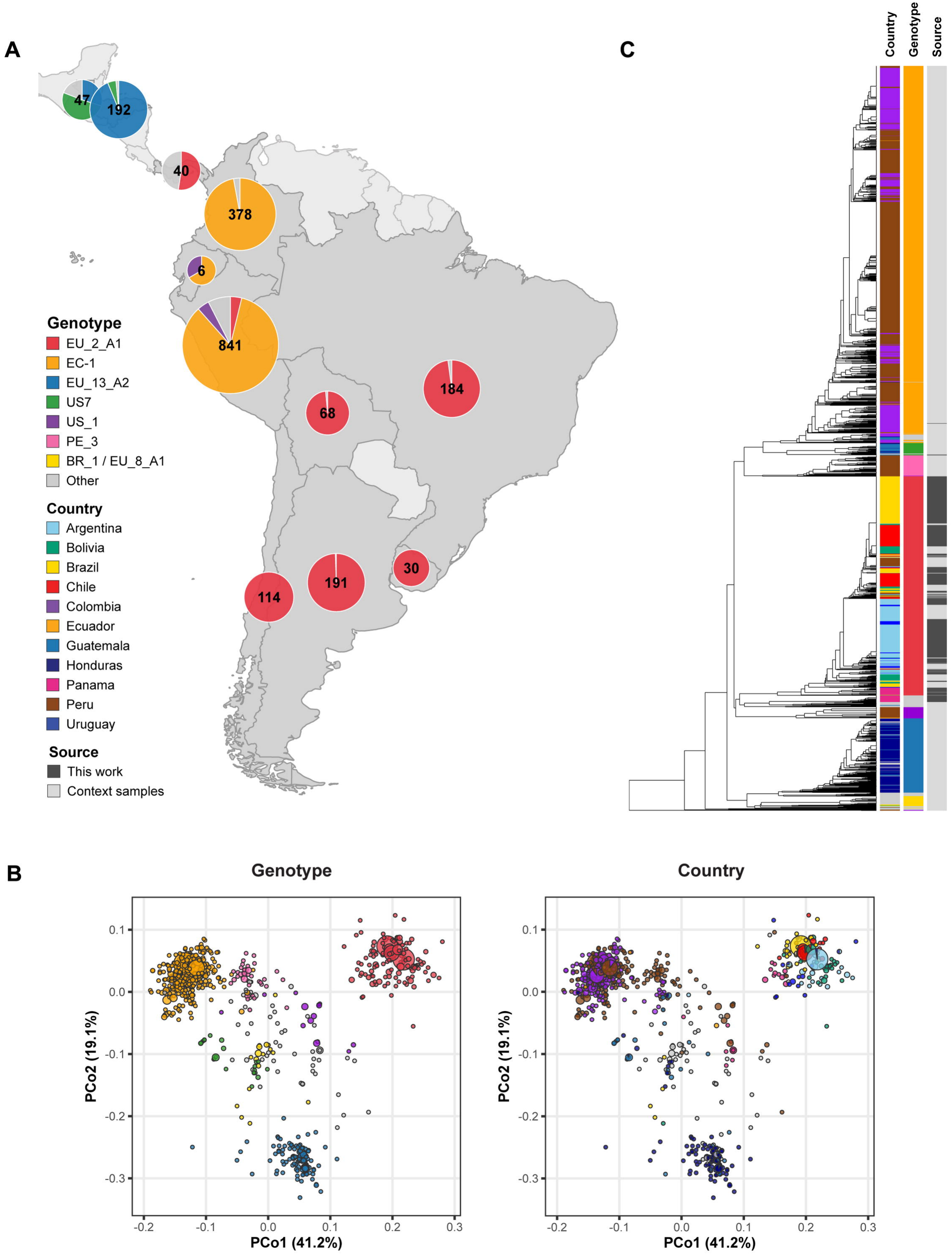
Genotype composition and genetic structure of *Phytophthora infestans* isolates from Latin America. SSR dataset of 2,182 isolates (Supplementary Table S1). (A) Genotype composition per country; pie charts are sized by, and labeled with, the number of isolates per country (all sampling years). (B) Principal coordinates analysis (PCoA) of Bruvo’s distance for all isolates, colored by genotype (left) and by country of origin (right). Each circle is a multilocus genotype (MLG), sized by the number of isolates sharing it; MLGs shared by more than one genotype or country are drawn as pie charts. Both plots share axes and point positions. (C) UPGMA dendrogram of Bruvo’s distance for all isolates; the columns at the tips show country of origin, genotype and source. The color keys to the left of A apply to all panels.

Across this continental dataset, five countries (Argentina, 190/191; Bolivia, 67/68; Brazil, 180/184; Chile, 114/114; and Uruguay, 30/30) harbored EU_2_A1 almost exclusively, together accounting for 581 of 587 isolates (99.0%), with no detectable co-occurrence of any other lineage after 2000 (Fig. 1A). The only non-EU_2_A1 isolates from these countries were the six historical isolates noted above, five BR_1 and one AR_1. In contrast, the northern Andean populations of Peru and Colombia remained dominated by the EC-1 lineage (as were four of the six Ecuadorian isolates), while in the Central American countries sampled (Honduras, Guatemala) the EU_13_A2 and US7 genotypes prevailed. Elsewhere in Latin America, EU_2_A1 was found only in Peru, where it was marginal (30 of 841 isolates), and in Panama (21 of 40), where it co-occurred with other genotypes rather than as the sole lineage (Fig. 1A). This near-complete replacement of pre-existing genotypes by a single clonal lineage across southern South America identified EU_2_A1 as the dominant epidemic clone in this part of the continent and motivated a more detailed genetic characterization of the lineage.

To confirm that these genotype assignments correspond to genuine, well-differentiated genetic clusters, we performed a Principal Coordinates Analysis (PCoA, Fig. 1B) and a UPGMA tree (Fig. 1C) based on Bruvo’s genetic distance on the full continental dataset. Isolates assigned to EU_2_A1 formed a single, cohesive cluster irrespective of country of origin: Argentine, Brazilian, Chilean, Bolivian, Uruguayan, Peruvian, Panamanian and European reference isolates all grouped together, clearly separated from isolates assigned to EC-1, EU_13_A2, US7 and other genotypes present in the dataset (PCo1 = 41.2%, PCo2 = 19.1%). Genotype assignments, UPGMA and PCoA cluster membership were fully concordant.

As an independent line of evidence, we generated amplicon-sequencing data for 20 Argentine isolates using a 96-locus panel and analyzed them, together with a set of European EU_2_A1 isolates and representatives of other genotypes, as a supplementary SNP-based dataset (Supplementary Fig. S2A). This analysis recovered the same pattern: the Argentine isolates grouped with the European EU_2_A1 reference isolates rather than with the other genotypes, yet clustered more tightly among themselves than with those European references. These results define EU_2_A1 as a widespread, dominant clonal lineage that has displaced pre-existing genotypes across southern South America.

### Argentina and Uruguay form a distinct population within a geographically structured EU_2_A1 lineage

Having established EU_2_A1 as the dominant clonal lineage across southern South America, we next asked whether it harbors internal population structure.

Restricting the analysis to all EU_2_A1 isolates (n = 641), we first let the structure emerge from the genotypes without any a priori grouping. In the PCoA (PCo1 = 33.9%, PCo2 = 18.1%; Fig. 2A), Panamanian isolates formed a fully separated group, while Argentine and Uruguayan isolates occupied a denser sub-region apart from those of Bolivia, Peru, Brazil and Chile. k-means clustering of the 146 clone-corrected genotypes, run without geographic labels^38^, selected K = 4 in 25 of 30 seeds: one cluster was almost entirely Argentine and Uruguayan (17 of 26 and 18 of 20 genotypes, plus a single Bolivian), one held every Panamanian genotype, and the remaining countries split into a Brazil–Chile–Peru cluster and a mainly Bolivian one that also absorbed the low-frequency Argentine genotypes (Supplementary Table S2). Based on these analyses, we pooled the countries into three groups used hereafter: Argentina–Uruguay, Panama, and the remaining countries, assigning each isolate by its country of origin rather than by its cluster membership.

**Figure 2.**
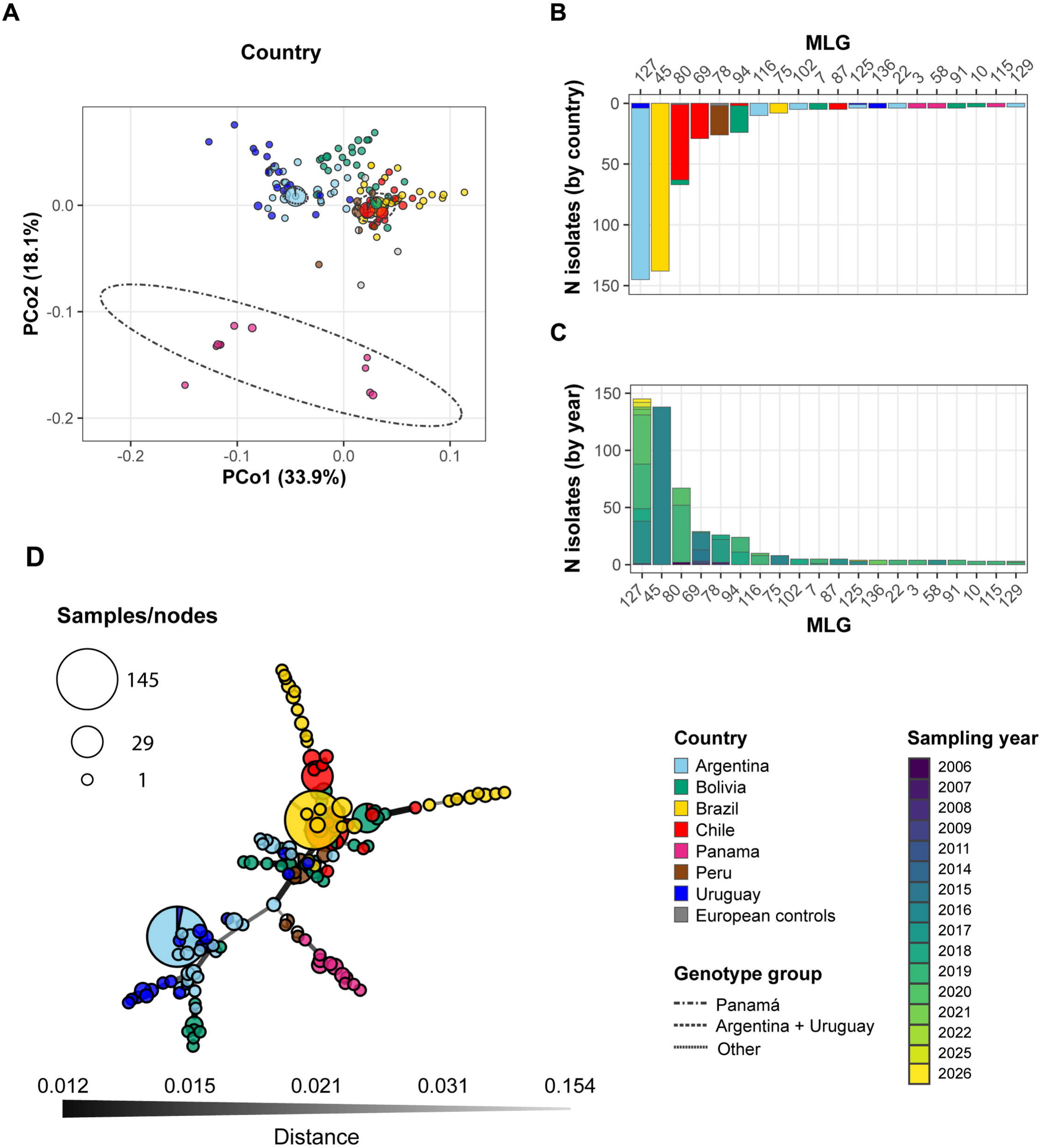
Population structure of the EU_2_A1 lineage. (A) PCoA of Bruvo’s distance for all EU_2_A1 isolates. Circles are MLGs, colored by country and sized by the number of isolates; MLGs shared among countries are drawn as pie charts. 95% confidence ellipses are drawn for the a priori groups Argentina + Uruguay (solid line) and Panama (dashed line). (B, C) Number of isolates of the 20 most frequent MLGs, colored by country of origin (B) and by sampling year (C), ordered by total frequency. (D) Minimum spanning network of EU_2_A1 MLGs based on Bruvo’s distance; nodes are MLGs, sized by the number of isolates and colored by country; edge shading and width reflect the genetic distance between connected MLGs (darker and wider edges, shorter distance).

Pairwise ΦST (Supplementary Fig. S2B,C) quantified this partition: lowest between Argentina and Uruguay (0.093) and highest for Panama (0.57–0.65 against every other country). Excluding Panama, Argentina and Uruguay remained differentiated from the other countries (0.23–0.36 and 0.35–0.48), which were only modestly differentiated among themselves (Bolivia, Brazil, Chile and Peru, 0.15–0.22) and weakly differentiated from the European reference isolates (<0.01–0.17; significant for Bolivia and Brazil, not for Chile and Peru). An AMOVA^39,40^ of this scheme, on clone-corrected genotypes, attributed 36.27% of the total molecular variance to differences between the three groups (p = 0.001). A cross-validated DAPC assigned one isolate per multilocus genotype (MLG) to the Argentine–Uruguayan group versus the rest with 99.5% accuracy (n = 137; 99.9% across all 641 isolates), with no MLG shared between the two groups.

Several features distinguish these groups. Within EU_2_A1 (Supplementary Table S2), Panama was the most diverse and least clonally dominated sub-population (highest expected heterozygosity, Hexp = 0.61, and evenness, E.5 = 0.85), whereas Argentina and Brazil were dominated by few genotypes (E.5 = 0.29 and 0.28), with Brazil carrying the strongest clonal signal (Ia = 1.81, *r̅*D = 0.21). This dominance is apparent in the two commonest MLGs (Fig. 2B,C), far more abundant than any other (MLG 127, 145 isolates; MLG 45, 138; versus 67 for the third) yet sharply different in distribution: MLG 45 was essentially restricted to Brazilian isolates from a single year (2015), whereas MLG 127 was predominantly Argentine (141 of its 145 isolates, the remaining four Uruguayan) and recurred across several consecutive years (Fig. 2C). We took this persistent, shared genotype as representative of the Argentine–Uruguayan group. Diagnostic loci reinforced these boundaries. Among the 220 Argentine and Uruguayan isolates within EU_2_A1 (190 and 30, respectively), allele 202 at PiG11 was carried by 211, 181 of the 190 Argentine and all 30 Uruguayan, and by none of the other 1,962 isolates in the dataset; allele 138 at D13 likewise predominated among them (90.7% of allele copies, versus allele 136 elsewhere). Panama, in contrast, carried a unique three-allele configuration at Pi4B (213/217/221), where the rest of the lineage was essentially fixed for allele 217. Finally, a minimum spanning network (Fig. 2D) placed MLG 127 apart from the diversified Brazil–Chile hub, separated by low-frequency Bolivian and Peruvian genotypes and extended by a dedicated sub-branch of Uruguayan isolates, with Panama forming a branch of its own. Together, these features set the Argentine–Uruguayan pair apart within an otherwise geographically structured lineage.

### The dominant Argentine lineage has a triploid genome

To characterize the genome of a representative isolate of the dominant Argentine lineage, we performed whole-genome sequencing of PiNSL-19 (MLG 127, carried by 141 of the 191 Argentine isolates; ∼37× coverage). Of the 29.7 million read pairs generated, 99.62% mapped to the T30-4 reference genome^8^ (96.08% properly paired; Supplementary Table S3).

Analysis of heterozygous SNPs revealed allele-balance patterns consistent with a triploid genome, as previously described for other clonal lineages of *P. infestans*^7,41^: most heterozygous positions showed allele-frequency peaks near 0.33 and 0.66 (Fig. 3A). Formal ploidy estimation with nQuire^42^ confirmed this, with the triploid model giving the best fit (Δlog-likelihood relative to the free model: triploid = 69,835; diploid = 396,699; tetraploid = 110,386). Consistently, gene-level copy-number estimates^7^ assigned three copies to the great majority of the 18,179 annotated T30-4 genes, with a minority present in two, four, or more copies (Fig. 3B).

**Figure 3.**
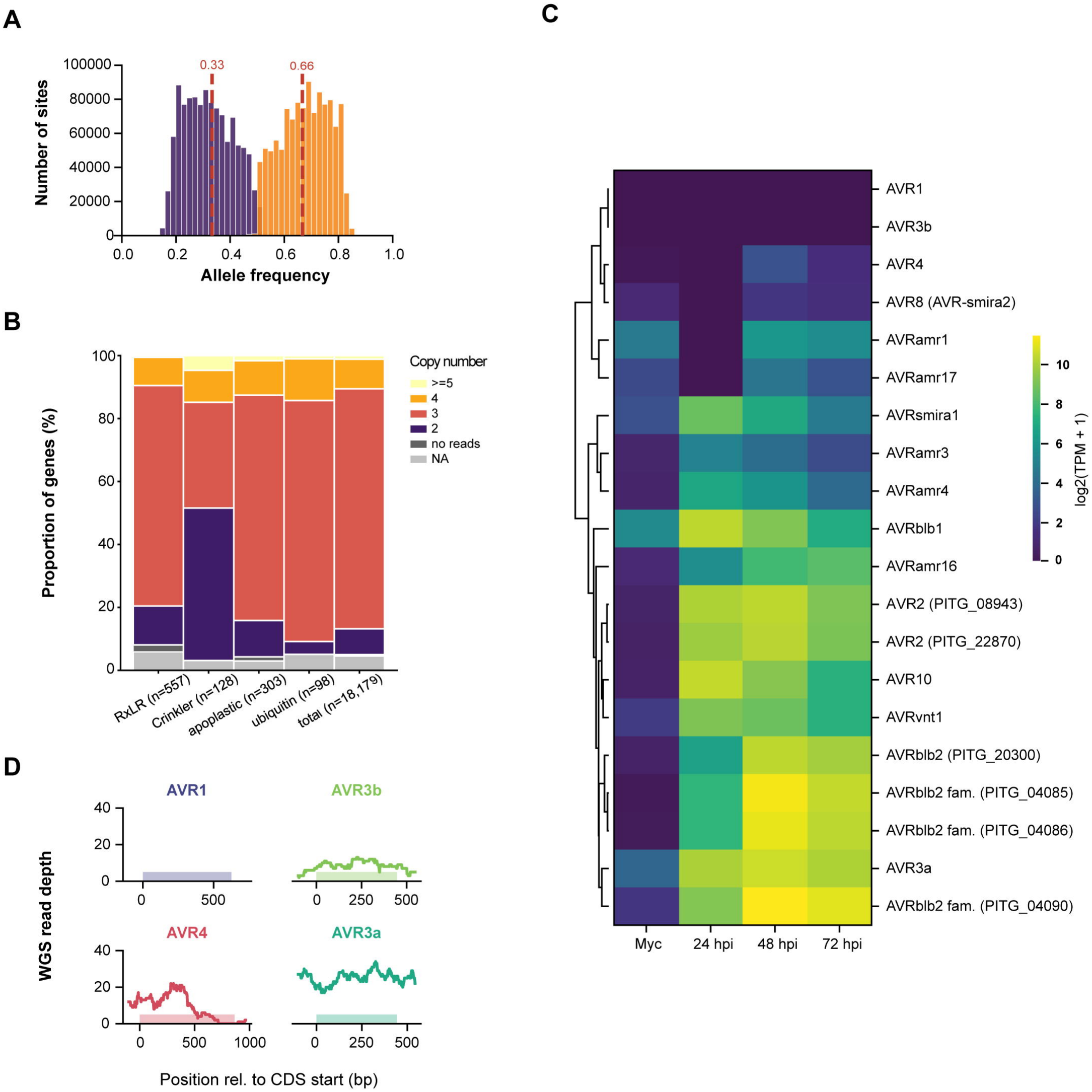
Genome and effector expression of isolate PiNSL-19. (A) Allele-frequency distribution at heterozygous SNPs from whole-genome sequencing; dashed lines mark 0.33 and 0.66. (B) Proportion of genes per copy-number class by effector family (RxLR, Crinkler, apoplastic, ubiquitin) and genome-wide (total); n, number of annotated T30-4 genes per category. The classes no reads and NA are the two outcomes of the coverage cross-check described in Methods and are not copy-number estimates: no reads, genes over whose coding sequence no aligned read covers a single base, read against the depth profiles; NA, genes for which no call could be made, either because the allele-balance method returned none or because the coding sequence reaches 10x at no base and the method is therefore inapplicable. (C) Mean log_2_(TPM + 1) of RxLR effectors with a described cognate NLR in *in vitro* mycelium (Myc) and at 24, 48 and 72 h post-inoculation (hpi) of cv. Spunta; rows ordered by hierarchical clustering (average linkage, Euclidean distance). (D) Whole-genome read depth along *AVR1* (PITG_16663), *AVR3b* (PITG_18215), *AVR4* (PITG_07387) and *AVR3a* (PITG_14371), including 100 bp flanks; shaded bars mark the coding sequence.

### PiNSL-19 lost *AVR1*, but expresses multiple effectors recognized by available *R* genes

To characterize the gene-expression program of PiNSL-19 during host colonization, we performed RNA-seq on potato (cv. Spunta) leaves infected with PiNSL-19 at 24, 48, and 72 hours post-inoculation (hpi), with *in vitro*–grown mycelium as baseline (30.7–32.7 million read pairs per sample; Supplementary Table S3). The fraction of reads mapping to the T30-4 reference was 93–94% in mycelium and, in infected leaves, increased progressively from 24 to 72 hpi (0.06–0.13%, 1.79–9.15%, and 12.8–19.5%, respectively), consistent with pathogen biomass accumulation; the low early fractions being expected for a hemibiotroph colonizing leaf tissue.

Differential expression relative to *in vitro* mycelium showed that, unlike RxLR and apoplastic effectors, none of the 128 annotated Crinkler genes were upregulated at any timepoint, and the Crinkler copy-number distribution was skewed toward two copies per gene rather than the genome-wide three-copy majority (Fig. 3B). However, read mapping for Crinklers was comparatively unreliable in both the whole-genome and RNA-seq data (per-timepoint volcano plots and read-mapping-quality assessment in Supplementary Fig. S3A and S3D), likely reflecting their highly repetitive structure and the short-read sequencing technology used here. Restricting the copy-number analysis to genes reliably mapped in the whole-genome data (mean MAPQ > 30) supports this interpretation: only 30 of the 128 Crinkler genes pass this filter (versus 78–88% of genes in every other category), and among the 29 of these that carry a copy-number call the three-copy majority is restored (51.7% three-copy versus 31.0% two-copy; compared with 82.7% and 6.6% genome-wide under the same filter). We therefore interpreted this family with caution and excluded it from the effector-focused analyses that follow. This exclusion has little consequence for the aim pursued here, since Crinklers, unlike RxLR effectors, have essentially no described cognate *R* genes and therefore offer no targets for resistance deployment.

We next focused on the RxLR effectors with a described cognate *R* gene relevant to resistance breeding: *AVR1*, *AVR2*, *AVR3a*, *AVR3b*, *AVR4*, *AVR8* (*AVRsmira2*), *AVR10*, *AVRvnt1*, *AVRblb1*, *AVRblb2*, *AVRamr1*, *AVRamr3*, *AVRamr4*, *AVRamr16, AVRamr17 and AVRsmira1* (Fig. 3C). Most of these genes were transcribed during infection, across a range of intensities and temporal patterns (Supplementary Fig. S3B,C). Four exceptions were apparent: no *AVR1* or *AVR3b* transcripts were detected at any infection timepoint or in the mycelium controls; *AVR4* was detected only at low levels at 48 and 72 hpi (mean TPM 6.4 and 1.9, versus more than 1,000 for *AVR2* and *AVR3a*). Also, *AVR8* (*AVRsmira2*, PITG_07558), recognized by *R8* (*Rpi-Smira2*), was essentially unexpressed at every timepoint (≤ 2.5 TPM). *R8* is therefore also unlikely to be effective against this lineage, alongside *R1*, *R3a* and *R3b*.

To determine whether the absence of transcripts reflected gene loss, we examined whole-genome read depth along these loci (Fig. 3D). No reads mapped along the *AVR1* coding sequence (PITG_16663), indicating that this gene has been lost from the PiNSL-19 genome. *AVR3b* (PITG_18215), by contrast, was covered along its full length and is therefore retained but transcriptionally silent; detection at 24 hpi is limited by the low pathogen read fraction at that timepoint, so the 48 and 72 hpi libraries carry most of the weight for this call. *AVR4* (PITG_07387) was covered along the first 714 bp of its 864 bp coding sequence but had no reads over the final 150 bp, with no internal gaps in coverage. Manual curation of the retained sequence revealed no premature stop codon and an intact reading frame across all 238 covered codons, so we did not recover the frameshift previously described as a route of *R4* escape^23^, and the few reads spanning the coverage boundary were too sparse to resolve a junction.

We validated the RNA-seq by RT-qPCR on four genes spanning the range of observed expression dynamics (PITG_08943, PITG_09173, PITG_13567 and PITG_07059) at each timepoint. The two methods agreed in the direction of change for 11 of 12 gene–timepoint combinations, and their log₂ fold changes were correlated across the panel (Pearson r = 0.88, R² = 0.77, p = 0.0002, n = 12), although RT-qPCR returned fold changes of smaller magnitude than RNA-seq (regression slope 0.50; Supplementary Fig. S4).

### Spunta is susceptible to all tested Argentine EU_2_A1 isolates, whereas Innovator resolves two virulence groups

To translate this effector profile into predicted resistance outcomes, we focused on two of the most relevant potato cultivars in Argentina. Spunta, by far the most widely grown potato cultivar for the fresh market, carries a single characterized late-blight *R* gene, *R1*, whereas Innovator, a processing variety of increasing importance, stacks four such genes: *R1, R2-like, R3a* and *R3b*.

We therefore examined the genomic and expression status of their cognate effectors in PiNSL-19. As shown above (Fig. 3C,D), *AVR1* (PITG_16663) is absent from the genome and *AVR3b* (PITG_18215), though present, is transcriptionally silent, whereas both loci annotated as *AVR2* (PITG_08943 and PITG_22870)^43,44^ and *AVR3a* were progressively induced from 24 to 72 hpi on Spunta (Fig. 4C). Notably, the expressed allele of *AVR3a* (PITG_14371) corresponds to the *AVR3a^EM^* variant, which is not recognized by *R3a* (Supplementary Fig. S5). Taken together, the loss of *AVR1*, the absence of *AVR3b* expression, and the presence of *AVR3a* only as the non-recognized *AVR3a^EM^* variant predict that resistance in Innovator would depend on recognition of AVR2 by R2-like, while Spunta would be expected to be susceptible.

**Figure 4.**
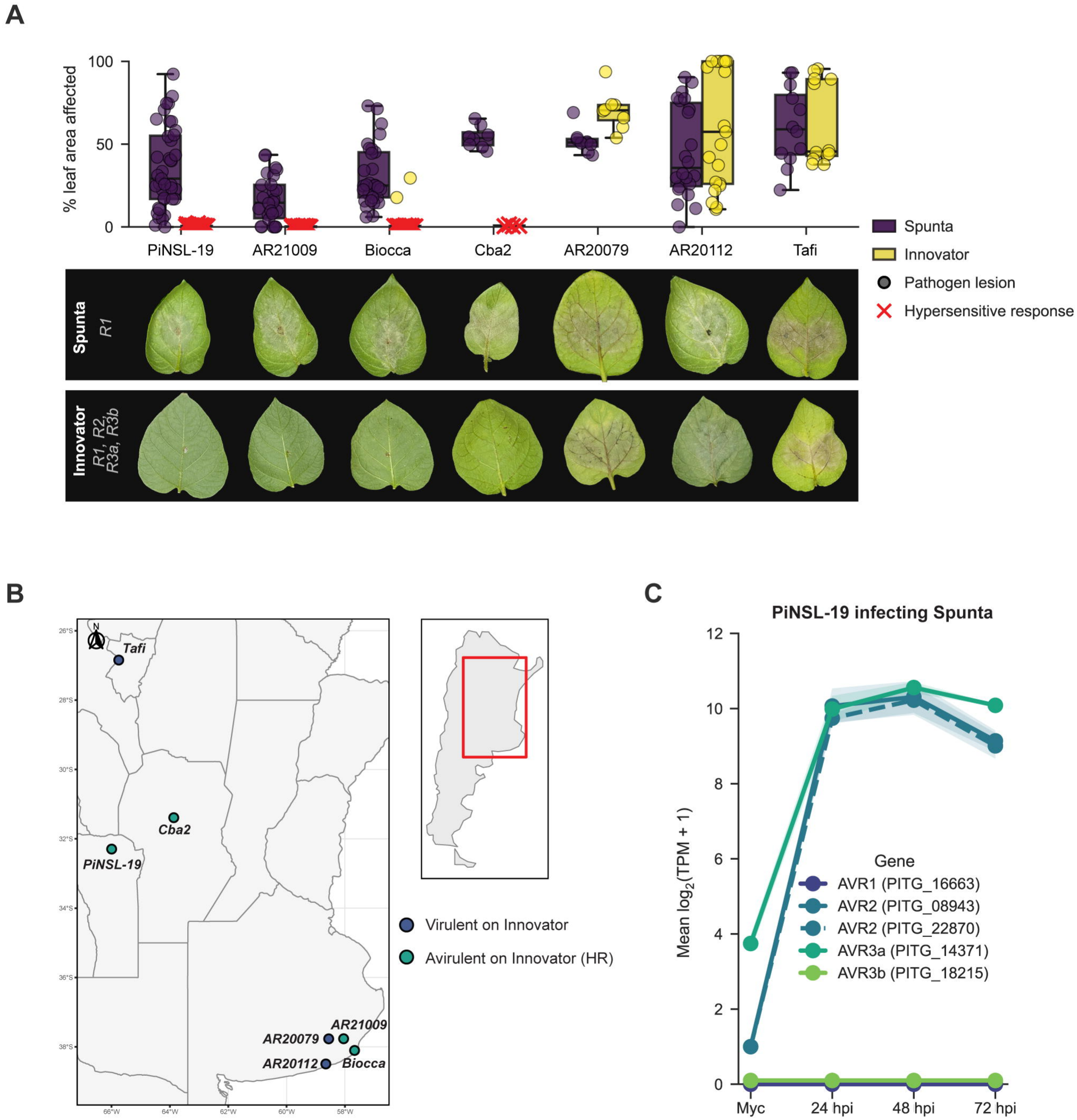
Infection of the potato cultivars Spunta and Innovator by Argentine EU_2_A1 isolates. (A) Top: percentage of leaf area affected on detached leaves of Spunta (*R1*; purple) and Innovator (*R1, R2-like, R3a, R3b*; yellow) at 5 days post-inoculation (dpi); points are individual leaves, and red crosses mark leaves scored as a hypersensitive response. Bottom: a representative leaf of each isolate on Spunta and on Innovator, in the same order as the boxplots above. (B) Sampling locations of the seven isolates, colored by phenotype on Innovator (virulent, or avirulent with a hypersensitive response, HR); the inset shows the mapped area within Argentina. Isolates AR20079 and AR21009 have an offset on their location so both points can be plotted, as they come from the same sampling location. (C) Mean log_2_(TPM + 1) of *AVR1*, *AVR3a*, *AVR3b* and the two loci annotated as *AVR2* in *in vitro* mycelium (Myc) and at 24, 48 and 72 hpi of cv. Spunta by PiNSL-19; shaded bands, ± 1 SD.

To test whether this single-isolate prediction generalizes, we assessed the virulence of seven Argentine EU_2_A1 isolates (PiNSL-19, AR20079, AR21009, AR20112, Biocca, Cba2 and Tafi), representative of the main potato-growing regions of Argentina (Fig. 4B), on detached leaves of Spunta and Innovator. Spunta was susceptible to all seven isolates, exhibiting extensive necrotic lesions with profuse sporulation. The proportion of leaf area affected nonetheless varied among isolates (medians ranging from 14.6% with AR21009 to 59% with Tafi) with no hypersensitive response observed in any case (Fig. 4A). This uniform susceptibility is consistent with the genomic loss of *AVR1*, which renders the *R1* gene Spunta carries ineffective. Innovator, in contrast, discriminated sharply between isolates (Fig. 4A). Four isolates (PiNSL-19, AR21009, Biocca and Cba2) elicited a hypersensitive response (HR), with tissue collapse restricted to the inoculation site, essentially no leaf area affected (≈0%), and no sporulation. The remaining three (AR20079, AR20112 and Tafi) overcame Innovator’s resistance, producing expanding, sporulating lesions comparable to those on Spunta (median leaf area affected ranging from 45.5% to 70.4%). Thus, virulence toward Innovator is not uniform within the Argentine EU_2_A1 lineage, and this variation is intraclonal: six of the seven isolates (PiNSL-19, AR20079, AR21009, AR20112, Cba2 and Tafi) carry an identical twelve-locus genotype, MLG 127 itself, and the seventh (Biocca) differs from it at a single locus, yet three elicited an HR on Innovator and three overcame it. Opposite outcomes on a commercial cultivar (resistance versus full susceptibility) therefore arise within a single clonal genotype that the SSR panel used to resolve the continental population cannot distinguish.

### Effector-informed *R* gene selection controls Argentine EU_2_A1 isolates

To validate the efficacy of candidate *R* genes corresponding to effectors expressed by PiNSL-19 during infection, and to assess whether protection extends across the panel of Argentine EU_2_A1 isolates, we conducted detached-leaf infection assays on transgenic *Nicotiana benthamiana* lines expressing *R1, R3a, Rpi-blb2, Rpi-amr1, or Rpi-amr3*^45,46^ against four isolates: two virulent towards Innovator (AR20079 and Tafi) and two avirulent on that cultivar (Cba2 and PiNSL-19).

Lines expressing *R1* or *R3a* were susceptible to all isolates, with lesion areas comparable to the empty-vector control, consistent with the *AVR1* loss and non-recognized *AVR3a^EM^* variant characterized in PiNSL-19 (Fig. 3C, D; Supplementary Fig. S5)^22^. By contrast, lines expressing *Rpi-blb2*, *Rpi-amr1*, or *Rpi-amr3* each mounted a hypersensitive response against all four isolates, restricting *P. infestans* to the inoculation site and preventing pathogen growth and sporulation (Fig. 5C). This included AR20079 and Tafi, which overcame Innovator: each of the three *R* genes individually controlled isolates from both virulence groups.

**Figure 5.**
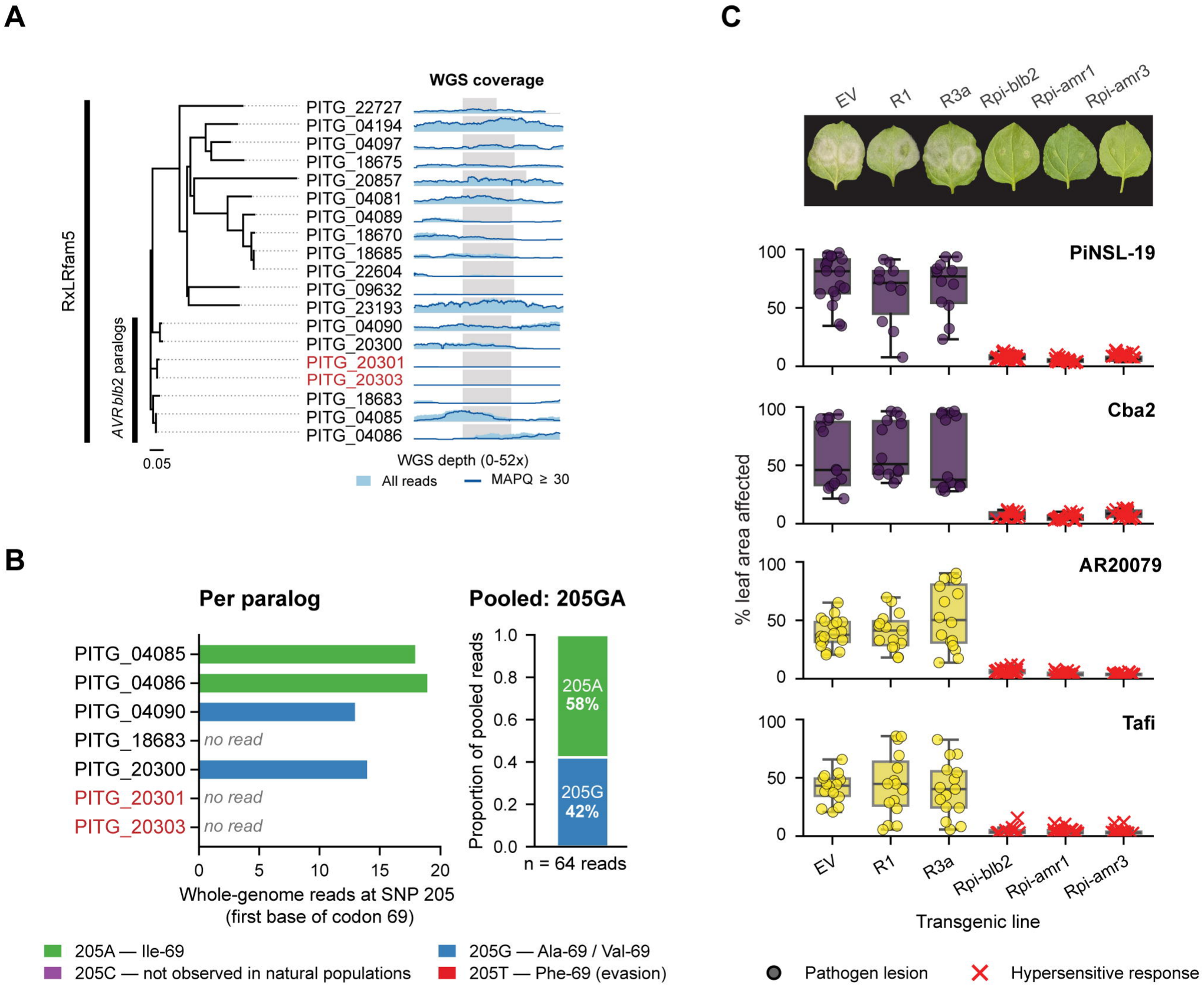
The *AVRblb2* family, SNP 205, and infection of transgenic *Nicotiana benthamiana* lines. (A) Neighbor-joining tree (p-distance; scale bar, 0.05; unrooted) of the 19 genes of the *AVRblb2* extended family annotated in T30-4, and the whole-genome read depth of isolate PiNSL-19 along each coding sequence ± 300 bp, as all reads (light fill) and reads with MAPQ ≥ 30 (dark line), on a common 0-52x scale; the shaded band marks the coding sequence. The outer bar spans RxLRfam5, the inner bar the seven *AVRblb2* paralogs. PITG_20301 and PITG_20303, in bold red, are the two paralogs annotated with Phe at residue 69 in the reference. (B) Left: base composition at SNP 205, the first base of codon 69, in each of the seven *AVRblb2* paralogs, from whole-genome reads counted without a mapping-quality filter; bars are colored by base and the key gives the residue each base specifies. Right: the same reads pooled across the seven paralogs, as proportions (n = 64 reads). (C) Top: a representative inoculated leaf of each transgenic line at 5 dpi, in the same order as the boxplots below. Bottom: percentage of leaf area affected by PiNSL-19, Cba2, AR20079 and Tafi on lines expressing the empty vector (EV), *R1, R3a, Rpi-blb2, Rpi-amr1* or *Rpi-amr3*; points are individual leaves, and red crosses mark leaves scored as a hypersensitive response.

Recognition of *AVRblb2* by *Rpi-blb2* is determined by the residue at position 69 within a variable paralog family (RxLRfam5: seven *AVRblb2* paralogs among 19 annotated genes)^47^, where a Phe residue at this position compromises recognition^24,48^. In PiNSL-19, the four paralogs present and expressed (PITG_04085, PITG_04086, PITG_04090 and PITG_20300) all encode a position-69 residue recognizable by *Rpi-blb2*, whereas the remaining three (PITG_18683 and the two Phe-69 evasion paralogs, PITG_20301 and PITG_20303) are absent (Fig. 5A). The low TPM values recorded for the absent paralogs reflect reads cross-mapped from their near-identical relatives, as expected for a family whose members differ at few positions. To test for the evasion allele without assigning reads to individual paralogs, we genotyped the paralog pool at codon 69 (SNP 205)^48^: the pooled reads carried only 205A (Ile-69, 58%) and 205G (Ala/Val-69, 42%), with no 205T (Phe-69; Fig. 5B). With zero observations in 64 pooled reads, the one-sided 95% upper bound on the frequency of the evasion allele is 4.6%, so a common Phe-69 variant is excluded but a rare one is not; a divergent Phe-69 paralog whose reads mapped to none of the seven annotated models would escape both approaches. Neither approach detected the Phe-69 evasion variant in PiNSL-19, consistent with the recognition of its *AVRblb2* by *Rpi-blb2* (Fig. 5C).

Across all five *R* genes, the outcomes observed *in planta* matched those predicted from the PiNSL-19 genome and transcriptome; *Rpi-blb2*, *Rpi-amr1* and *Rpi-amr3* controlled isolates of both virulence groups, including those that overcome Innovator. Profiling the expressed effector repertoire of a representative isolate can therefore guide the selection of R genes effective against the local population.

## Discussion

Our integrated analysis of 191 Argentine isolates (144 from this work) confirms that the Argentine *P. infestans* population is dominated by the EU_2_A1 clonal lineage, which accounted for 190 of the 191 isolates; the single exception was AR_1, a historical genotype collected in 1999. The genome and transcriptome reported here are, to our knowledge, the first for an EU_2_A1 isolate, and address a conspicuous lack of genomic resources for a lineage now so widely distributed^6,49,50,51,52^. Derived from a single representative isolate, they constitute a first reference point for the lineage rather than a survey of its variation.

Our genotype data begin to fill in this continental picture when considered alongside those of Lindqvist-Kreuze et al.^36^, Patarroyo et al.^29^, Izarra et al.^37^ and Silva et al.^53^, which together provide, for the first time, a continental overview of *P. infestans* genotype composition in South America. Because these studies differ in sampling intensity, geographic coverage and collection period, this overview is uneven and should be regarded as a first approximation rather than a systematic continental survey. Within these limits, the composition appears geographically structured rather than uniform: the northern Andean populations (Peru, Colombia) remain under EC-1 dominance, documented in Peruvian samples from 2005 to 2018, whereas Argentina, Uruguay and Chile show EU_2_A1 as a persistent presence over a similar period. Bolivia and Brazil, less continuously surveyed, show the same near-total EU_2_A1 dominance wherever they have been sampled. Together, these patterns are consistent with a broad displacement of the BR_1, AR_1 and US_1 populations that predominated in Brazil, Argentina and Chile before 2005^31,32^.

In Brazil, our isolates link the two temporally separated groups analyzed by Silva et al.^53^ (sampled in the 2000s and in 2020–2024). Their more recent collection found the Brazilian potato-associated population split between EU_2_A1 and a second lineage, EU_37_A2, absent from earlier surveys. The combined data document a succession from BR_1 to EU_2_A1 and, more recently, to co-occurring EU_2_A1/EU_37_A2 in Brazilian potato fields. This second lineage was first detected in the Netherlands in 2013 and has been associated with reduced sensitivity to the fungicide fluazinam^54,63^. Fluazinam is registered for late blight control in Brazil, but the sensitivity of Brazilian *P. infestans* populations to this fungicide has not been assessed; whether fungicide selection contributes to the establishment of EU_37_A2 there remains to be tested, as does whether local populations shift as the lineage spreads across potato-growing regions in Brazil and neighboring countries.

Beyond its continental dominance, EU_2_A1 is not internally homogeneous. The population-structure analysis resolved it into three groups: a differentiated Argentine–Uruguayan pair, a divergent Panamanian group, and the remaining South American isolates (Brazil, Chile, Peru and Bolivia). The Argentine and Uruguayan isolates are the most closely related and cohesive cluster within the lineage. This structure is consistent with a regionally circumscribed sub-population, arising either from shared seed-potato exchange between the two countries or from drift and effector diversification within a clonal background. The SSR data cannot distinguish these alternatives, but the pattern indicates that the southern South American population is a differentiated sample of a single continental clone. This is supported by the amplicon-based phylogeny that discriminated European and Argentine EU_2_A1 isolates (Supplementary Fig. S2). Panamanian isolates differ in another respect: they show a distinct allelic configuration at the Pi4B locus, with alleles 213, 217 and 221 at comparable frequencies, in contrast to the near-fixation of allele 217 elsewhere in the lineage. This divergence most plausibly reflects either an independent origin of the Panamanian and southern South American EU_2_A1 populations or geographic isolation following a shared origin, a distinction that our current sampling cannot resolve. The earliest records of EU_2_A1 are European from 1996^6^. Together with the first southern South American reports in 2006 (Chile), this points to a European origin followed by export to the Americas in seed tubers, although reconstructing the likely trade routes will require further investigation.

Clonal dominance in this region has not translated into phenotypic uniformity. In infection assays on two of the most important potato cultivars in Argentina (Spunta and Innovator), isolates differed in virulence despite being indistinguishable both at the 12 SSR loci and across the 96-locus SNP panel. Such within-clone variation is consistent with the capacity of *P. infestans* to diversify its effector repertoire despite predominantly asexual reproduction^55^. One such route is the loss of effector genes recognized by host NLRs, which removes the trigger for recognition. PiNSL-19 illustrates this directly: *AVR1* is absent from the genome; *AVR3b*, although retained, is transcriptionally silent^56^; and the expressed *AVR3a* allele is the *AVR3a^EM^* variant, which evades *R3a*-mediated recognition^22^ and now predominates in contemporary populations^10^. Each of these changes disables an *R* gene deployed in the cultivars tested here. Spunta carries *R1* as its only characterized late-blight *R* gene and was therefore susceptible to every isolate. Innovator additionally stacks *R2-like*, *R3a* and *R3b*, but against PiNSL-19 *R1* and *R3b* have no effector to recognize and *R3a* cannot recognize the EM variant, so none can be activated; recognition of *AVR2* by R2-like^43,44,57^ remains the only known interaction that could confer resistance in this cultivar. This predicts resistance in Innovator, as observed for PiNSL-19; yet three of the isolates tested here overcame it, implying that they escape even *AVR2* recognition. We hypothesize that differential *AVR2* expression, as shown by Gilroy et al.^43^, underlies this difference, though confirming it will require transcriptomic profiling across additional isolate–cultivar combinations. Four avirulent and three virulent isolates establish that both phenotypes occur within the lineage, but not their frequency in the field, which would require a sample designed for that purpose.

By contrast, the effectors that these isolates do express proved to be exploitable targets. Transgenic *N. benthamiana* lines carrying *Rpi-blb2*, *Rpi-amr1* or *Rpi-amr3* each mounted an HR against isolates of both virulence groups, irrespective of the within-lineage variability described above (Fig. 5). In the crop background, transgenic Spunta lines expressing a combination of *Rpi-blb2*, *RB* and *Rpi-vnt1.1*, the same three-gene stack previously deployed in African highland varieties^58^, controlled isolates from this same collection^59^. The expression data account for this result: PiNSL-19 strongly induces *AVRvnt1* (PITG_16294; mean TPM rising from 3 in mycelium to 552 at 24 hpi) and *AVRblb1* (PITG_21388), alongside the *AVRblb2* paralogs described above, so each of the three recognition specificities in that stack has a cognate effector expressed by the dominant Argentine genotype.

In the northern Andes the situation differs. Evasion of *Rpi-vnt1.1* by the EC-1 lineage that predominates in Peru and Colombia is attributed to the absence of *AVRvnt1* transcripts^25^, whereas the same gene is among the most strongly induced effectors in the lineage dominating the south of the continent. Whether a given *R* gene is useful therefore depends on the local pathogen population. The point of these experiments is not that these genes are uniquely suited, but that profiling the effectors expressed by a representative isolate can identify resistance specificities effective against the local population.

On this basis, a reorientation of late blight resistance breeding in Argentina is warranted: cultivars carrying *R1* and *R3a* provide no effective barrier against the dominant lineage, whereas *R* genes selected against its expressed effectors do. Past deployments have been limited more by the cost of bringing varieties to market than by field performance. The *Rpi-blb1/Rpi-blb2* cultivar Fortuna gave good field resistance but was withdrawn because the costs of bringing it to market in Europe were judged prohibitive^60^. Verifying a deployed stack also requires effector-level assays, since each *R* gene in a stack is epistatic to the others, masking their individual contributions^60^. The same effector plasticity that underlies the within-lineage variation described above, however, means that no single resistance gene can be considered safe indefinitely: *AVRblb2*, for example, belongs to the most expanded and variable effector family examined here, with evasion alleles that already exist in the species and are merely absent in PiNSL-19. Effector-informed selection is therefore most valuable not as a one-off choice of genes but as a framework for deploying (and periodically revisiting) stacks of effector-matched *R* genes, whose durability will depend on continued pathogen population surveillance and effector profiling. The commercial approval of transgenic potato in Argentina^61^ provides a realistic route to deploy such stacks.

Surveillance of this kind need not take the same form in every country. The measurement itself transfers: the presence, allelic state and expression of an AVR gene mean the same thing wherever they are recorded. What differs is the set of R genes carried by the cultivars grown locally, against which those results are read. In Great Britain, where several lineages turn over rapidly and fungicides are the main control measure, monitoring is frequent and broad, and focuses largely on aggressiveness traits and fungicide insensitivity^62,63^. In the United States, a single lineage, US-23, has predominated on both potato and tomato for more than a decade^2,64^, so genotypic turnover is slower, but the long storage period that supplies year-round processing makes tuber infection an endpoint that foliar assays do not capture. Argentina is the opposite case. With 141 of the 191 Argentine isolates analyzed here sharing a single multilocus genotype, SSR frequencies change little from one season to the next, yet isolates of one genotype differ in virulence on a commercial cultivar (Fig. 4A). Marker-based monitoring of a clonal population thus becomes uninformative at the point where effector-level data are most needed. The same disconnect is seen in Europe, where resistance to CAA and OSBPI fungicides does not correspond to SSR type^63^. A shared effector-enriched locus panel would make such monitoring comparable between countries, while allowing each to interpret the result against its own deployed R genes.

The durability of any deployment will ultimately depend on sustained monitoring of *P. infestans* genetic diversity across the region, which is distinctive in one further respect. Wild Solanaceae are more abundant and diverse across South America than in most regions where the pathogen is studied, the native *Solanum* diversity of Argentina (123 documented species^65^, some susceptible to *P. infestans*^66^) being one local instance. Interactions with wild or secondary hosts may therefore contribute more to population dynamics here than elsewhere, a largely unexplored dimension of the regional picture. Together, the continental population framework and the effector-level characterization of the dominant Argentine lineage presented here offer a path beyond the region’s historical reliance on fungicides: a basis for anticipating resistance breakdown and for the knowledge-based deployment of durable resistance.

## Materials and Methods

### Isolate collection and genotyping

This work contributed 476 *P. infestans* isolates from seven countries (Brazil, n = 165; Argentina, n = 144; Chile, n = 109; Panama, n = 39; Uruguay, n = 16; Guatemala, n = 2; Colombia, n = 1), sampled between 2006 and 2026. Of the new 144 Argentine isolates, 27 were collected between 2019 and 2021 from symptomatic potato leaves in the main production regions of Argentina (southeastern Buenos Aires, Córdoba, Tucumán and San Luis provinces); the remaining SSR profiles presented in this work were obtained from FTA cards DNA extraction of diseased leaves. Isolations were performed from lesion margins and cultured on rye sucrose agar (RSA) supplemented with PCNB, benomyl, ampicillin and rifampicin; DNA was extracted using a CTAB-based protocol. A further 47 Argentine isolates genotyped with the same 12-SSR panel were retrieved from the public dataset of Patarroyo et al.^29^, giving 191 Argentine isolates in total.

Isolates were genotyped at the 12 SSR loci described by Li et al.^67^ (primers in Supplementary Table S4) by capillary electrophoresis. Fragment analysis was performed on a 3500xL Genetic Analyzer with the GeneScan 500 LIZ size standard (Applied Biosystems), and alleles were called with GeneMapper v4.1. Genotyping was carried out at the Genomics Unit of the Institute of Biotechnology, CICVyA, INTA Castelar, a node of the Argentine Consortium of Genomic Technology (CATG), under an ISO 17025 quality management system. Every run included reference isolates from the WUR and James Hutton Institute collections, and most runs also included the AR_1 profile, the lineage that prevailed in southeastern Buenos Aires in the late 1990s^32^, so that each new set of samples could be read against it. Allele calls from the five published source datasets were compared locus by locus against the ladder of the isolates typed here before pooling. Eleven of the twelve loci were mutually consistent. At Pi4B, allele 204 occurred only in one source dataset and only in isolates of the EC-1 lineage, whose counterparts in the other datasets carry allele 205 at otherwise identical twelve-locus genotypes; we treated it as a binning offset and recoded it to 205, which reduced the number of distinct multilocus genotypes in the full dataset from 748 to 740. Genotype assignments for isolates retrieved from public sources followed the designations reported in their original publications. Isolates generated in this work were assigned a genotype by comparing their twelve-locus allele profiles, locus by locus, with those of the EuroBlight reference isolates typed alongside them; assignments were subsequently confirmed by PCoA clustering and UPGMA topology (see Population genetic analyses). European reference isolates were kindly provided by David Cooke (James Hutton Institute). The historical Argentine isolate AR99001 (1999) was assigned to AR_1 by comparison with reference profiles held at the same institute. The AR lineages were originally defined with mating type, allozyme and RG57 RFLP markers32; the assignment reported here is based on the twelve-locus SSR profile.

A subset of 96 effector-enriched nuclear loci was additionally amplicon-sequenced (Floodlight Genomics, USA; primers in Supplementary Table S4). Reads were aligned to the T30-4 reference with BWA-MEM^68^ and variants were called with bcftools^69^ (call -mv, default diploid model); the full pipeline and parameters are available on GitHub (https://github.com/marcejuarez90/Phytophthora_infestans_of_Argentina). Only biallelic SNPs with FILTER = PASS and at most 20% missing calls were retained, and genotypes were encoded as the ALT-allele fraction derived from the GT field. Isolate relationships were summarized with a neighbor-joining tree built from Prevosti’s genetic distance, with branch support from 1,000 bootstrap replicates over SNP columns.

### Population genetic analyses

Several country-of-origin labels among the European reference isolates provided by D. Cooke were unified as EU_controls (full mapping at https://github.com/marcejuarez90/Phytophthora_infestans_of_Argentina). All population genetic analyses were carried out in R (version 4.3.1). Genotypic diversity (MLG count, eMLG, Shannon’s *H*, Stoddart & Taylor’s *G*, Simpson’s 1−λ, Hexp, E.5) and clonality (*Ia*, *r̅*D, 999 permutations) were computed in poppr^40^; missing data were low throughout (at most 0.87% per locus across the 2,182 isolates, Pi63 being the highest). Bruvo’s distance, and the PCoA, UPGMA dendrogram and minimum spanning network derived from it, used all twelve loci, as did the k-means clustering and the discriminant analyses; the pairwise ΦST analysis applies poppr’s default exclusion of loci with more than 5% missing data to its clone-corrected subset (n = 146 genotypes) and was therefore computed on eleven loci, Pi63 being excluded at 7.5% missing within that clone-corrected subset. Population structure was assessed with a minimum spanning network and a PCoA on Bruvo’s distance^70^ (repeat length 2 bp per locus, except 3 bp at the trinucleotide loci Pi63 and Pi70; computed with bruvo.dist in poppr 2.9.8 at ploidy = 3, using the package’s default average of the genome-addition and genome-loss models; cmdscale, variance from positive eigenvalues), and with AMOVA^39^ (poppr.amova, ade4, clone-corrected, 999 permutations). The relationships among all SSR-genotyped isolates were summarized as a dendrogram built by UPGMA (average-linkage) clustering of Bruvo’s distance and annotated by country of origin, assigned genotype and sample source (this work vs. context samples; Fig. 1C).

Within EU_2_A1, structure was first examined without using the country of origin, by k-means clustering of the principal components of the allele frequencies (find.clusters in adegenet^38^; up to 50 PCs, *k* = 1–8, 10 random starts, 100,000 iterations), selecting *K* with the diffNgroup criterion on the BIC. Because heavily sampled clones dominate allele frequencies, the analysis was run both on all isolates and on clone-corrected data (one isolate per MLG within each country); the *K* selected was recorded over 30 random seeds, and the reproducibility of each partition over 10 random starts was measured with the adjusted Rand index. Differentiation between countries was quantified as pairwise ΦST from AMOVA on clone-corrected genotypes (Bruvo’s distance, the same 11 loci for every pair, 9,999 permutations, Holm correction; countries with at least five genotypes), and the resulting ΦST matrix was clustered by average linkage. The a priori hypothesis Argentina + Uruguay versus Panama versus the remaining EU_2_A1 isolates was then cross-validated with a supervised DAPC (xvalDapc; 100 replicates, 90/10 training/test partition, up to 50 PCs), run both on all isolates and on one isolate per MLG within each group. All code and parameters are available at https://github.com/marcejuarez90/Phytophthora_infestans_of_Argentina.

### Whole-genome sequencing, ploidy, copy number and gene presence/absence

Isolate PiNSL-19 was chosen for whole-genome sequencing (Illumina NovaSeq 6000, PE150, two lanes; ∼37× coverage, based on the size of the *P. infestans* T30-4 reference genome, 241 Mb^8^), trimmed with flexbar^71^, aligned to T30-4 (GCF_000142945.1) with BWA-MEM^68^, and variant-called with samtools/bcftools^69^. Ploidy was inferred from the genome-wide allele-frequency distribution at heterozygous sites, visualized as a histogram and formally assessed with nQuire^42^. Gene-level copy number was estimated following the allele-balance approach of Knaus et al.^7^ using the vcfR package^72^ (window and threshold parameters at https://github.com/marcejuarez90/Phytophthora_infestans_of_Argentina). Genes whose coding sequence is covered but reaches 10x at no base, the conventional minimum depth for calling a heterozygous genotype, are reported as NA. Complete gene losses were identified relative to the T30-4 annotation as genes with no read coverage along their entire length (custom script, see https://github.com/marcejuarez90/Phytophthora_infestans_of_Argentina). Coding sequences of *AVR1*, *AVR2*, *AVR3a*, *AVR3b*, *AVRblb2*, *AVRamr1* and *AVRamr3* were manually curated from WGS and RNA-seq read alignments in IGV^73^.

Per-base read depth along *AVR1* (PITG_16663), *AVR3b* (PITG_18215), *AVR4* (PITG_07387) and *AVR3a* (PITG_14371) was obtained from the PiNSL-19 WGS alignment with a custom script based on samtools (avr_gene_depth_profile.py, GitHub), counting all reads and, separately, reads with MAPQ ≥ 30, and plotted over each coding sequence ± 100 bp.

### Transcriptome sequencing and differential expression during infection of Spunta

PiNSL-19 was inoculated on detached *S. tuberosum* cv. Spunta leaves (5 × 10^4^ zoospores/mL); *in vitro* grown mycelium (RSA plates) served as the reference condition. RNA was extracted (Trizol) from leaf tissue at 24, 48 and 72 hpi in three independent experiments (n = 2 biological replicates for mycelium, n = 2 at 24 hpi, n = 3 at 48 hpi and n = 2 at 72 hpi; nine libraries in total) and sequenced (Illumina NovaSeq 6000, PE150). Only one library (A4) was obtained from experiment A, so the 48 hpi timepoint has three replicates and the remaining conditions two; experiment is therefore partly confounded with replicate at 48 hpi, where the pathogen read count spans 5.3-fold across the three libraries (565,568 to 2,970,463; Supplementary Table S3). Reads were aligned to T30-4 with HISAT2^74^; gene-level counts were obtained with HTSeq^75^, and TPM values used in gene-specific expression plots were generated with StringTie^76^. Differential expression was tested with DESeq2^77^ (|LFC| > 2, Benjamini–Hochberg adjusted p < 0.05 relative to *in vitro* mycelium); full results are provided in Supplementary Table S5, which reports both the unadjusted and the adjusted p value of each contrast.

For the curated effector panel (Fig. 3C), the mean log₂(TPM + 1) of each gene was computed per condition (*in vitro* mycelium, 24, 48 and 72 hpi) from the StringTie TPM matrix, and genes were ordered by hierarchical clustering of these profiles (average linkage, Euclidean distance).

Per-gene read-mapping quality control was performed across the full annotated effector repertoire (RxLR, Crinkler, apoplastic). For each effector gene, using its exon structure from the T30-4 GTF annotation, reads overlapping the gene body were pooled separately across (i) all RNA-seq BAM files and (ii) the WGS BAM file, excluding unmapped, secondary, supplementary and duplicate reads. For each pooled set, mean and median mapping quality (MAPQ), the fraction of reads with MAPQ = 0, the fraction of reads with more than one reported alignment (NH:i tag, available for the HISAT2-aligned RNA-seq reads but not set by BWA-MEM for the WGS reads), and per-base read depth and breadth of coverage (≥1×, ≥10×) across the gene’s exonic footprint were computed. Mapping-quality metrics were compared between Crinkler and each of RxLR and apoplastic using two-sided Mann–Whitney *U* tests. For the WGS run, each gene’s mapping-quality metrics were additionally correlated with its assigned copy number (Knaus et al. method, above) within each effector category using Spearman’s rank correlation, to test for a dose–response relationship between mapping ambiguity and the copy-number call. To assess whether this mapping bias distorts the copy-number distribution itself, the per-family copy-number breakdown was recomputed after restricting to genes with mean MAPQ > 30 in the WGS data.

Expression-mode clustering (Supplementary Fig. S3B,C) was performed on RxLR and apoplastic effector genes only; Crinkler-family genes were excluded given the mapping-quality concerns described above. Genes with a significant expression change at one or more infection timepoints (|log₂FC| > 2, adjusted *p* < 0.05) were retained (n = 173) and first split by the sign of their mean log₂FC across the three timepoints (induced, mean > 0, n = 155; repressed, mean ≤ 0, n = 18). Within each direction, genes were grouped by expression kinetics with k-means clustering of their z-scored three-timepoint profiles (15 random initializations, lowest-inertia solution retained), which groups genes by trajectory shape independently of magnitude. The number of clusters was set to three for induced and two for repressed genes by inspection of inertia and cluster interpretability over k = 2–4, and the resulting five modes are numbered 1–5 by mean raw profile magnitude.

### RT-qPCR validation of gene expression

As an independent check of the RNA-seq data, RT-qPCR was performed on four genes (PITG_08943, PITG_09173, PITG_13567 and PITG_07059). Leaf-disc samples were collected at 24, 48 and 72 hpi, together with *in vitro* mycelium as the calibrator, from three independent biological replicates per condition, and stored in liquid nitrogen until use. Total RNA was extracted from 200 mg of frozen leaf tissue with TRIzol (Invitrogen) following the manufacturer’s instructions. First-strand cDNA was synthesized with the GoScript Reverse Transcription kit (Promega). Quantitative PCR was performed with HOT FIREPol EvaGreen qPCR Mix, Solis BioDyne on a DNA Engine Opticon® 2 System, with the gene-specific primers listed in Supplementary Table S4 and the elongation-factor gene PITG_10941 (EF2a) as the reference for normalization. Relative expression was calculated by the 2^−ΔΔCt^ method, comparing each infection timepoint to the *in vitro* mycelium control, the same contrast used in the RNA-seq analysis. For each gene and timepoint, the RT-qPCR log₂ fold change (−ΔΔCt) was compared with the corresponding RNA-seq value (Supplementary Table S5); agreement was quantified by Pearson correlation and by ordinary least-squares regression of the RT-qPCR values on the RNA-seq values (n = 12).

### *AVRblb2* paralog-family analysis

The *AVRblb2* extended family was taken as the 19 genes annotated “*AVRblb2* family, secreted RxLR effector peptide” and assigned to RxLRfam5 in the reference effector annotation^47^. Protein sequences of all 19 *AVRblb2* genes were aligned with MAFFT^78^ (--auto), and the corresponding p-distance matrix was used to reconstruct the neighbor-joining tree in Fig. 5A. Presence or absence of each gene in PiNSL-19 was assessed from the whole-genome alignment with a custom script based on samtools (extract_avrblb2_coverage.py, GitHub), which reports *per-base* depth along each coding sequence ± 300 bp, counting all reads and, separately, reads with MAPQ ≥ 30. A gene was called present when at least one read covered every base of its coding sequence, absent when no read covered any, and partial otherwise. Depth itself is not informative here, because every member of the family lies below the genome-wide median gene depth (41x), as near-identical copies distribute their reads among themselves. Expression of each gene was taken from the genome-wide StringTie TPM matrix as the mean per condition (*in vitro* mycelium; 24, 48 and 72 hpi), the same quantity reported for the curated effector panel, and the per-gene mapping-quality metrics of the RNA-seq alignment (mean MAPQ and the fraction of multi-mapped reads, NH > 1; Supplementary Fig. S3D) were used to judge whether a paralog’s transcript signal is its own or cross-mapped from a near-identical relative.

The residue-69 polymorphism was genotyped following the single-nucleotide approach of Oliva et al.^48^, who target the first base of codon 69 (nucleotide 205 of the coding sequence, “SNP 205”). The seven *AVRblb2* paralogs are each 100 amino acids long and align without gaps, so nucleotide 205 is the same coding position in all of them. Coding coordinates were derived exon- and strand-aware from the T30-4 annotation, and every gene model was verified by translation against its expected residues before any base was counted. Reads overlapping these positions were counted without a mapping-quality filter: because the paralogs are near-identical, multi-mapping reads are the informative ones, and a read originating from any Phe-69 gene carries 205T wherever it maps.

### Infection assays on commercial potato cultivars and transgenic *Nicotiana benthamiana*

Sporangia suspensions were prepared by flooding 14-day-old *P. infestans* cultures on RSA with 5 mL of sterile water and incubating at 4 °C for 90 min to induce zoospore release. Zoospores were counted with a Neubauer hemocytometer and adjusted to 5 × 10^4^ zoospores/mL. For detached-leaf assays, leaflets from the third and fourth leaves of 4-week-old greenhouse-grown *S. tuberosum* cv. Spunta and cv. Innovator were used. For *N. benthamiana* assays, leaves from 5-week-old transgenic plants expressing *R1, R3a, Rpi-blb2, Rpi-amr1* or *Rpi-amr3,* kindly provided by Prof. Jonathan Jones and Prof. Sophien Kamoun (The Sainsbury Laboratory) were used. Leaves or leaflets were placed on individual water-agar plates and inoculated with 10 µL drops of zoospore suspension, then incubated under a 16/8 h light/dark photoperiod at 20 °C. At 5 dpi, leaves were photographed and lesion area was quantified as the percentage of infected leaf area with the R package pliman^79^. Inoculation sites showing rapid cell death restricted to the inoculation point, without lesion expansion or sporulation, were scored as a hypersensitive response (HR) and distinguished from expanding necrotic lesions. Leaves scored as HR were measured in the same way and with the same software: the quantified area is the collapsed tissue at the inoculation site.

For *N. benthamiana* assays, each isolate was evaluated in three independent experiments, each including all six plant lines (*EV, R1, R3a, Rpi-blb2, Rpi-amr1* and *Rpi-amr3*) inoculated simultaneously. To account for variation in absolute disease levels across experiments, lesion-area measurements were normalized within each experiment as a log ratio relative to the mean disease area of EV plants from the same experiment [disease_log = log(disease / mean_EV)]. For each isolate, a linear model with plant line as a fixed effect (lm(disease_log ∼ line)) was fitted, and each transgenic line was compared against EV using Dunnett contrasts (glht, multcomp^80^). For *S. tuberosum* assays, disease-area data were arcsine-square-root transformed to stabilize variance; a two-way linear model was fitted with variety, isolate and their interaction as fixed effects and experiment as a blocking variable, and isolates were compared within each variety by Tukey’s HSD (emmeans^81^).

## Author contributions

Conceptualization, M.E.S., M.E.J. and A.M.F.L.; methodology, M.E.S., M.E.J., A.M.F.L., D.E.L.C., K.L., F.F.B.A. and L.M.C.; software, M.E.J.; validation, M.E.J., A.M.F.L., V.L. and D.E.L.C.; formal analysis, M.E.S., M.E.J., A.M.F.L., D.E.L.C., V.L., K.L., F.F.B.A. and L.M.C.; investigation, M.E.J., A.M.F.L., J.M.A., J.G. and M.F.; data curation, M.E.J., A.M.F.L. and D.E.L.C.; visualization, M.E.J. and M.E.S.; funding acquisition, M.E.S., K.L. and D.E.L.C.; project administration, M.E.S.; supervision, M.E.S.; writing (original draft), M.E.J. and M.E.S.; writing (review and editing), all authors. All authors read and approved the final version of the manuscript.

## Data availability

The data that support the findings of this study are available from the corresponding author, María Eugenia Segretin, upon reasonable request. Whole-genome sequencing and RNA-seq data have been deposited at NCBI under BioProject accession PRJNA1543601 and will be publicly available from January 1^st^, 2027. The SSR genotype dataset is provided in Supplementary Table S1, and the analysis code and parameters are available at https://github.com/marcejuarez90/Phytophthora_infestans_of_Argentina.

## Acknowledgements

This work was funded by Grants PICT-2016-0741 and PICT-2019-04419 from Agencia Nacional de Promoción Científica y Tecnológica (ANPCyT, Argentina). D.E.L.C. acknowledges funding from the Scottish Government Rural and Environment Science and Analytical Services Division (RESAS) and technical support for pathogen genotyping; isolates of *Phytophthora* are held under Scottish Government Authorisation PH/07/2026. Sampling and genotyping across the region were carried out within TizonLatino (https://tizonlatino.github.io/), a network of Latin American late blight researchers. We thank the colleagues who provided isolates and field samples: Samantha Zanotta (Instituto Biológico de São Paulo, Brazil), Paula Colnago and Victoria Moreira (Facultad de Agronomía, Universidad de la República, Uruguay), Silvia Restrepo (Universidad de los Andes, Colombia), Ivette Acuña (INIA Remehue, Chile), and Rodrigo Morales and Arnulfo Gutiérrez (IDIAP, Panama); the Guatemalan samples were contributed through the network. Part of the Argentine, Chilean and Panamanian isolates were collected within the FONTAGRO regional project “Early warning system for sustainable preventive management of potato late blight (*Phytophthora infestans*) in Latin America” (ATN/RF 16678-RG), executed by INIA (Chile) with INTA (Argentina), INIAP (Ecuador) and IDIAP (Panama). We thank Prof. Jonathan Jones and Prof. Sophien Kamoun (The Sainsbury Laboratory) for the transgenic *Nicotiana benthamiana* lines, Dr. Verónica Giammaria for technical support, and Mauricio Contreras and Pablo Sousa Sánchez for critical reading of the manuscript and their suggestions. M.E.S. and F.F.B.A. are research scientists of the Consejo Nacional de Investigaciones Científicas y Técnicas (CONICET, Argentina) and professors at Universidad de Buenos Aires (UBA) and Universidad Nacional de Quilmes (UNQ), respectively; M.E.J. is a postdoctoral fellow of CONICET and teaching assistant at Universidad Nacional de Luján (UNLu); A.M.F.L. is a researcher at Instituto Nacional de Tecnología Agropecuaria (INTA); M.F. is a research assistant of CONICET; V.L. is a PhD student; J.G. is an undergraduate student; J.M.A. carried out this work in Argentina and is now a PhD student at The Sainsbury Laboratory (TSL). M.E.S. and M.E.J. thank the Argentine public university and research system for the free, high-quality education and research training it has provided to generations of scientists. M.E.S. and M.E.J. call the attention of the international scientific community to the severe dismantling of Argentina’s scientific system, driven by unprecedented cuts to science funding and the abrupt termination of long-standing science and technology policies.

## Supplementary Figures legends

**Supplementary Figure S1.**
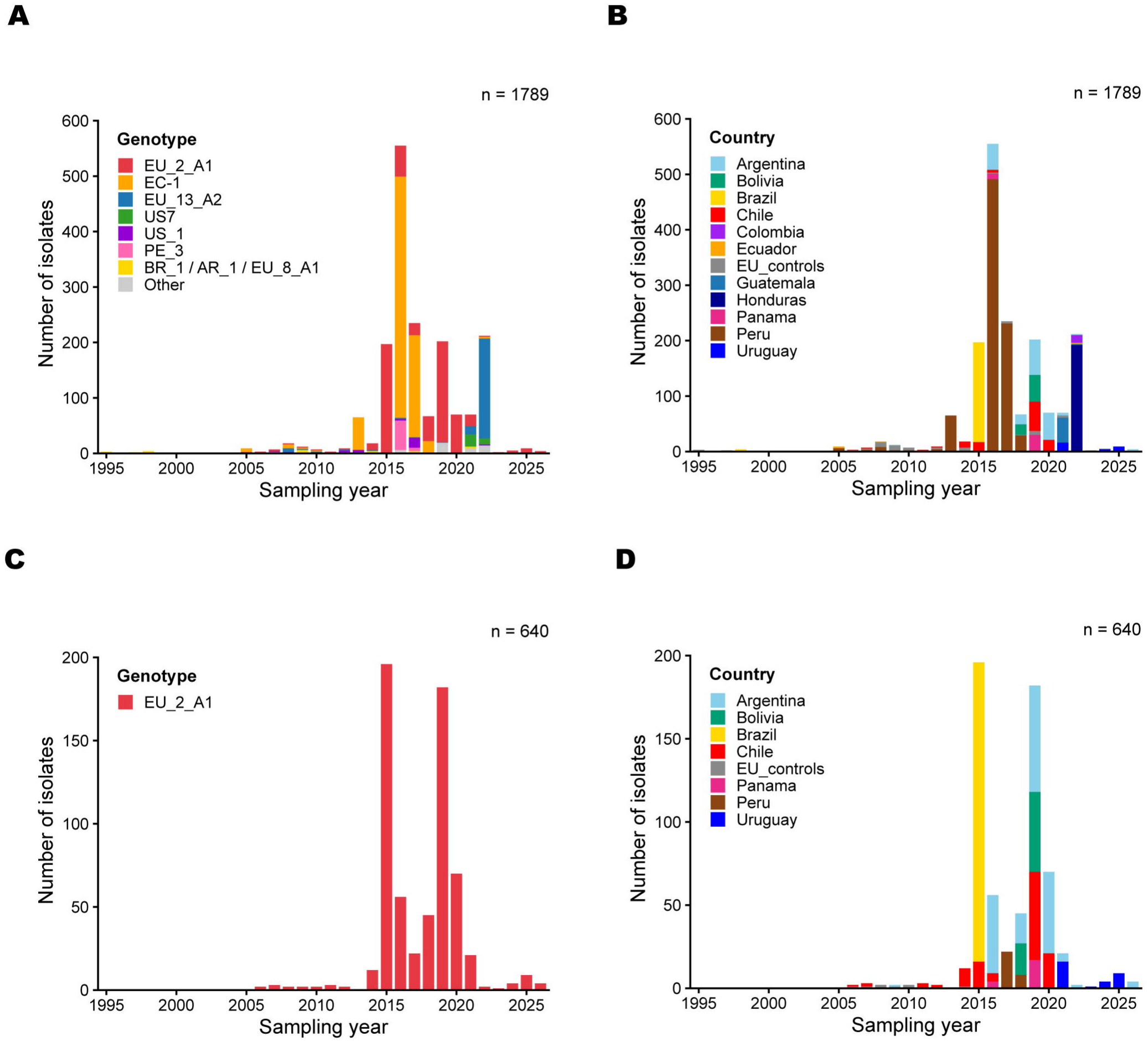
Sampling years of the SSR-genotyped isolates. Number of isolates per sampling year for the whole dataset (A, B; n = 1,789) and for the EU_2_A1 lineage (C, D; n = 640), colored by genotype (A, C) and by country of origin (B, D). Isolates without a recorded sampling year are not shown (393 of 2,182 overall; 1 of 641 EU_2_A1). EU_controls, isolates of the EuroBlight reference panel.

**Supplementary Figure S2.**
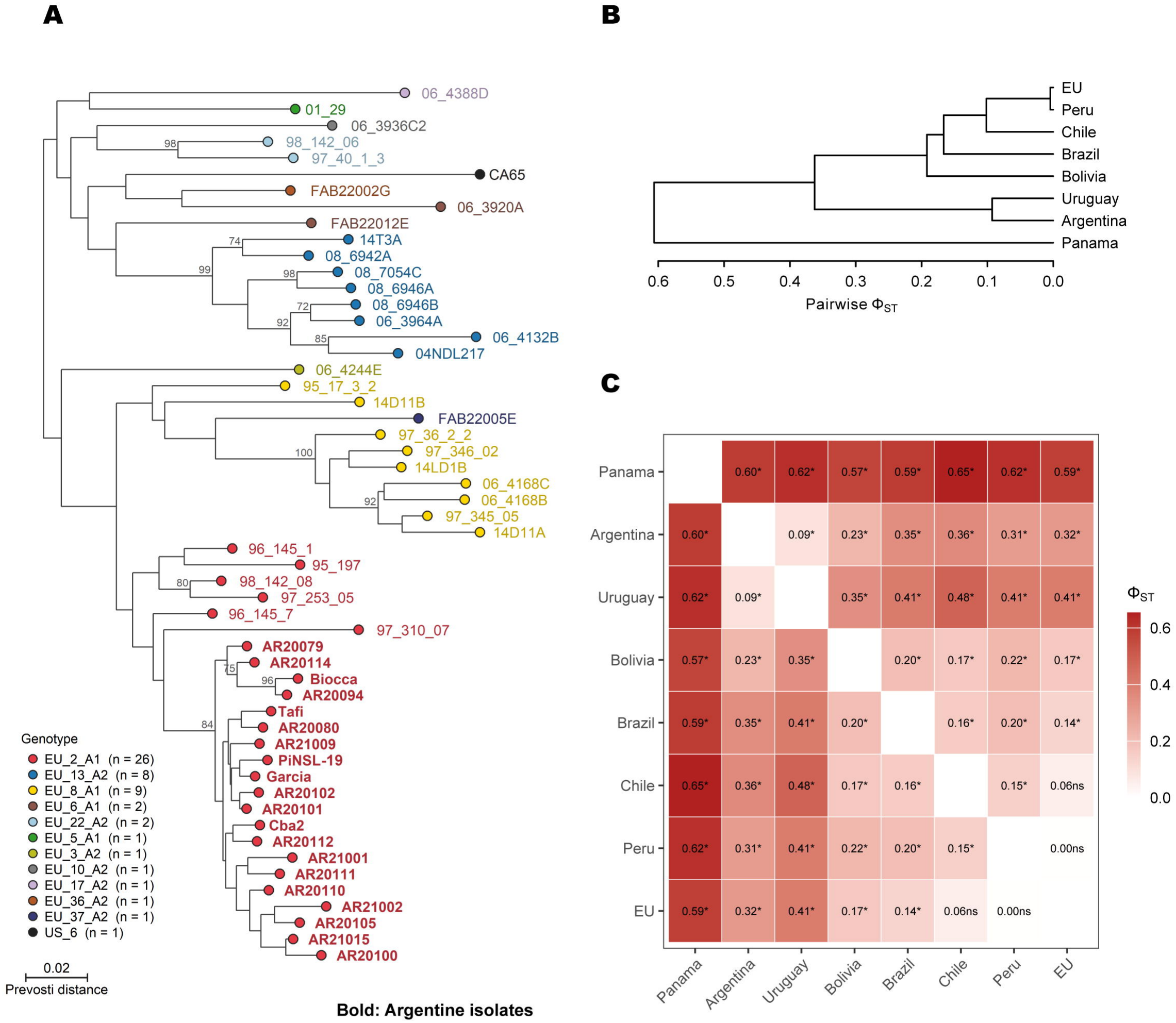
Amplicon-based phylogeny and pairwise differentiation within EU_2_A1. (A) Neighbor-joining tree of Prevosti’s distance from SNPs at 96 effector-enriched amplicon loci, for 20 Argentine EU_2_A1 isolates (bold), European EU_2_A1 isolates and reference isolates of other genotypes. Tips are colored by genotype (number of isolates per genotype in the legend); node labels are bootstrap support values of at least 70% (1,000 replicates); scale bar, Prevosti’s distance. (B) Average-linkage clustering of countries by pairwise ΦST. (C) Pairwise ΦST between countries within EU_2_A1 (AMOVA on clone-corrected data, Bruvo’s distance, 9,999 permutations), with countries ordered as in B; *, significant after Holm correction; ns, not significant. EU, European reference isolates.

**Supplementary Figure S3.**
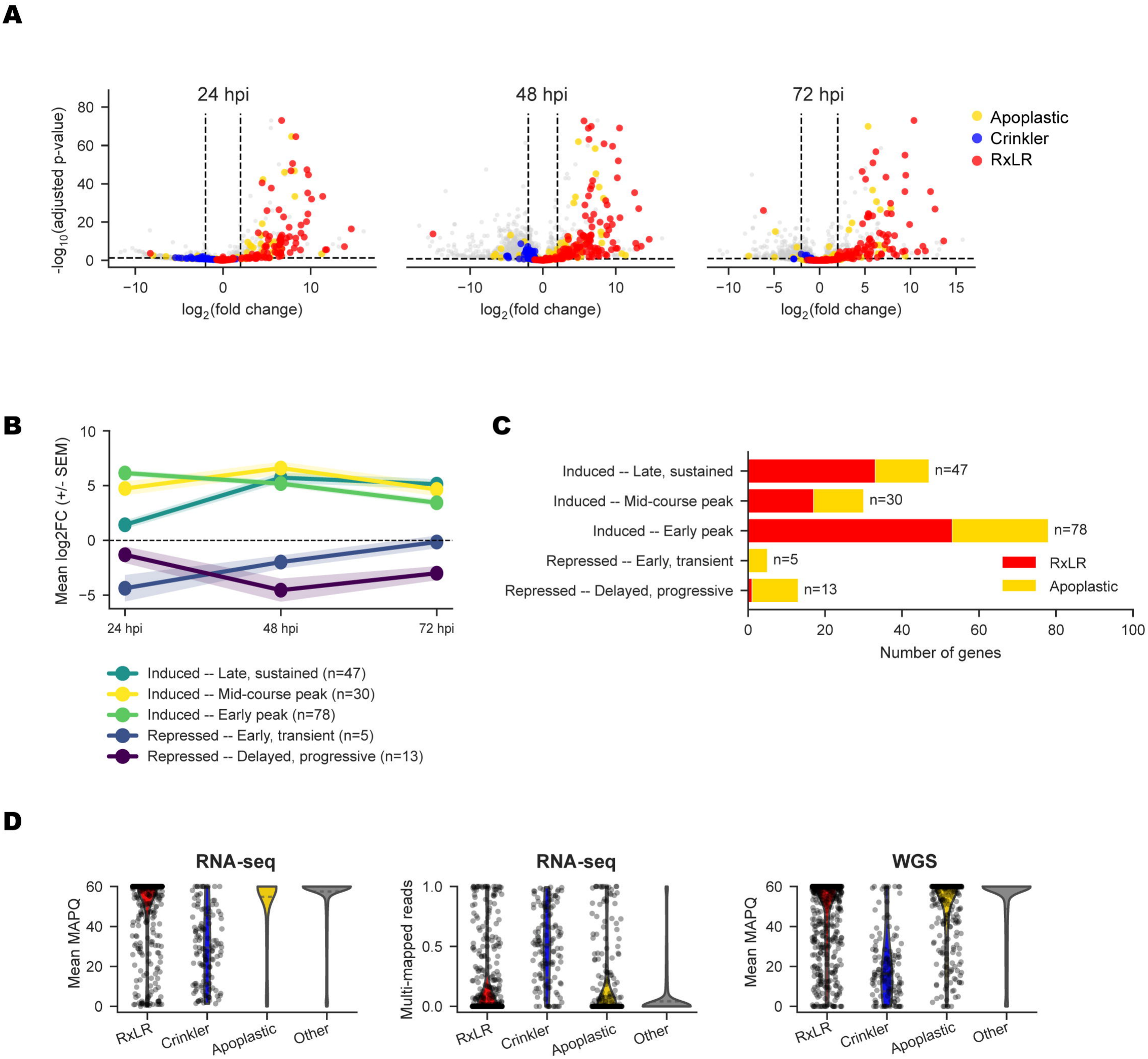
Differential expression of PiNSL-19 effectors during infection and read-mapping quality by effector family. (A) Volcano plots of differential expression at 24, 48 and 72 hpi of Spunta relative to *in vitro* mycelium; effectors are colored by family (RxLR, red; Crinkler, blue; apoplastic, yellow) and all other genes are grey; dashed lines mark |log_2_FC| = 2 and adjusted p = 0.05. (B) Mean log_2_FC (± SEM) per expression mode of the RxLR and apoplastic effectors with a significant change at one or more timepoints (n = 173). (C) Number of genes per expression mode, by effector family. (D) Per-gene read-mapping quality by effector family and genome-wide (Other): mean mapping quality (MAPQ) of the pooled RNA-seq alignment and of the whole-genome alignment, and fraction of multi-mapped reads (NH > 1) in the RNA-seq alignment; violins show the distribution and points the individual genes. The whole-genome data were aligned with BWA-MEM, which does not report the NH tag, so they have no multi-mapped fraction.

**Supplementary Figure S4.**
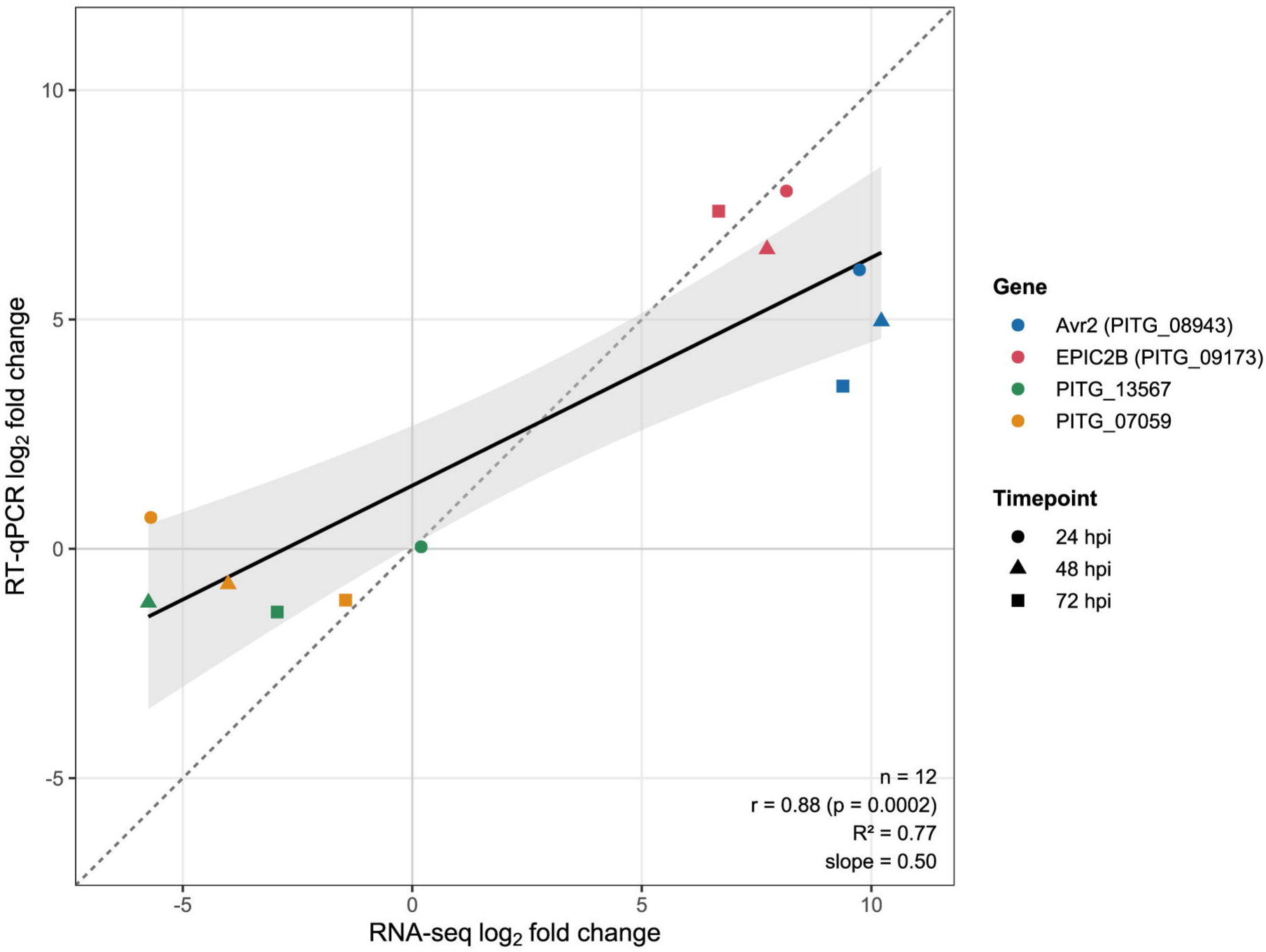
RT-qPCR validation of the RNA-seq data. RT-qPCR against RNA-seq log_2_ fold change relative to *in vitro* mycelium, for four genes at 24, 48 and 72 hpi (12 gene–timepoint combinations). Solid line, least-squares regression with its 95% confidence band (grey); dotted line, the 1:1 relationship. Pearson r = 0.88 (p = 0.0002); R² = 0.77; slope = 0.50.

**Supplementary Figure S5.**
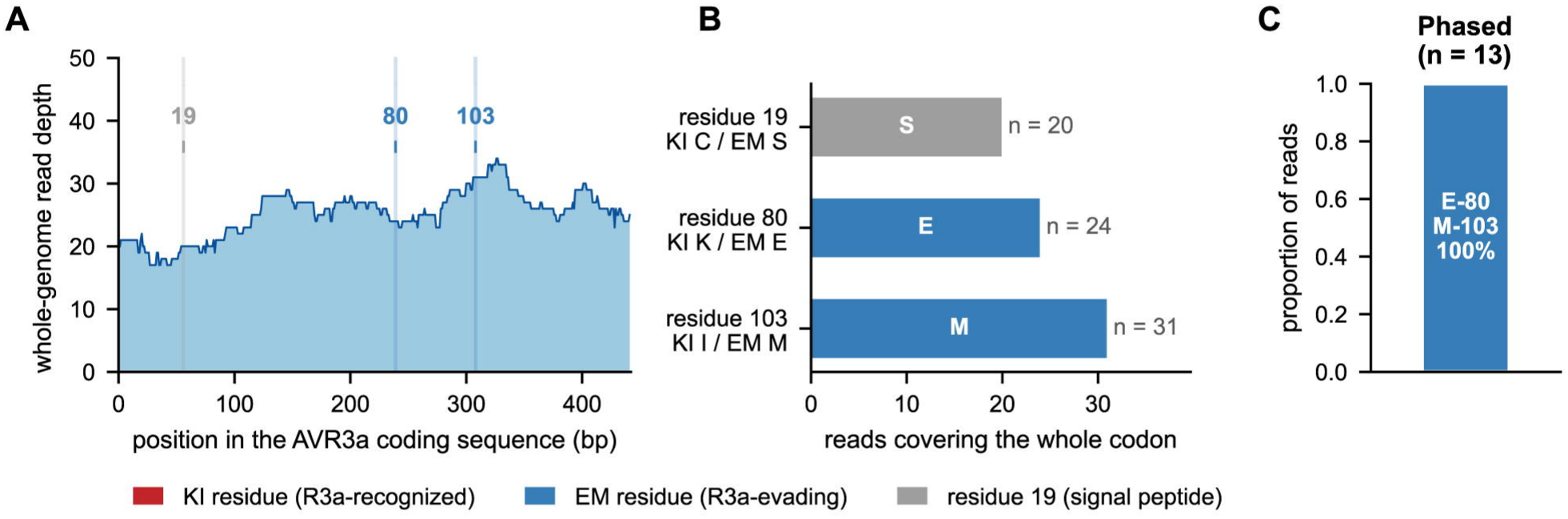
The *AVR3a* allele of isolate PiNSL-19. (A) Whole-genome read depth along the *AVR3a* (PITG_14371) coding sequence; the shaded bands mark the three codons at which the *AVR3a^KI^* and *AVR3a^EM^* alleles differ, labeled by residue number; residue 19 lies in the signal peptide and is shown in grey throughout. (B) Residue at each of those three sites, in the reads that cover the whole codon, colored by the allele it belongs to and labeled with its one-letter code; n, reads per site. (C) Haplotype of residues 80 and 103 in the reads that cover both codons, which together span 72 bp.

## Supplementary information

**Table S1. Isolates and SSR genotypes.**

Twelve-locus SSR profiles of the 2,182 isolates analyzed, with sampling country, origin, year and coordinates where recorded. Genotype is the lineage label as reported by its source; Genotype_analysis is that label after the synonymies used here (PE_7.1 → EU_2_A1, EC_1 → EC-1, US_7/US_7_A2 → US7), which is the grouping every figure and count in the text uses. amplicon_Seq marks the 20 Argentine isolates also sequenced at the 96 amplicon loci of Supplementary Fig. S2A. Alleles are triploid calls separated by “/”.

**Table S2. Population structure and diversity of the EU_2_A1 lineage.**

Eleven sheets covering the 641 EU_2_A1 isolates (137 multilocus genotypes). K-means clustering by country and the K chosen over 30 random seeds; pairwise ΦST between countries on clone-corrected genotypes (Bruvo’s distance, 11 loci, 9,999 permutations, Holm-adjusted); cross-validated DAPC of the a priori Argentina + Uruguay grouping; AMOVA of the three-group scheme; and genotypic diversity and clonality (poppr) by country, locus, lineage and sampling year. Each analysis is given for all isolates and for clone-corrected data (one isolate per MLG within each country); the Notes sheet states the parameters.

**Table S3. Sequencing and alignment metrics.**

Read counts and alignment statistics for the whole-genome and RNA-seq libraries of PiNSL-19: read pairs, concordant and discordant pairs, and the percentage of pairs mapped, per sample and timepoint.

**Table S4. Primers.**

Two sheets. General primers: RT-qPCR and genotyping primers, with sequence, Tm, GC content, target gene and purpose. Amplicon Seq: the 96-locus amplicon panel, with the sequence, position, length, Tm, GC content and predicted product size of each primer.

**Table S5. Gene expression of PiNSL-19.**

Two data sheets for all 18,179 annotated T30-4 genes. DE: log_2_ fold change against *in vitro* mycelium at 24, 48 and 72 hpi, with the raw p value and the Benjamini-Hochberg adjusted p value of each contrast; the counts reported in the text use adjusted p < 0.05 with |log_2_FC| > 2. TPM: the StringTie matrix, one column per library plus the per-condition means. An empty p value means DESeq2 did not test the gene (independent filtering on low counts) and does not mean it is silent; see the Notes sheet.

